# circTmem59–tRNA-derived fragment crosstalk promotes endothelial ferroptosis via arachidonic acid metabolism in pulmonary hypertension

**DOI:** 10.64898/2026.12.01.770440

**Authors:** Yu-pei Gao, Sha-sha Song, Tong-yi Ning, Dan-ni Gao, Xue-yin Liao, Hao-xue Feng, Xiao-xu Zhao, Shan-shan Wang, Hao Yuan, Ya Xu, Li-xin Zhang, Qiu-ju Bu, Wen Qin, Cui Ma, Hang Yu, Da-ling Zhu

## Abstract

Ferroptosis of pulmonary arterial endothelial cells (PAECs) contributes to pulmonary vascular remodeling in pulmonary hypertension (PH). Arachidonic acid (AA), a polyunsaturated fatty acid, can influence ferroptosis through lipid peroxidation and the production of bioactive lipid mediators. We investigated whether circular RNAs (circRNAs) interact with stress-responsive tRNA-derived fragments (tRFs) to regulate AA metabolism and endothelial ferroptosis in PH. We found that circTmem59 was upregulated in hypoxic PAECs and in lung tissue and plasma from mice exposed to SU5416 anld hypoxia (SuHx). circTmem59 silencing reduced cell injury and ferroptosis-associated changes. Targeted metabolomic profiling of AA metabolism and rescue experiments identified the cyclooxygenase-2 (COX-2)/prostaglandin E2 (PGE2) axis as a downstream mediator of circTmem59-associated ferroptotic changes in hypoxic PAECs. To investigate how circTmem59 regulates *Cox2*, we screened candidate circTmem59-binding tRFs and selected tRFdb-3026a. Molecular dynamics simulations indicated that the modeled RNA complex remained stable. Luciferase reporter assays and RNA pull-down supported a sequence-specific interaction between circTmem59 and tRFdb-3026a. Mutating the binding site weakened this interaction and reduced ferroptosis-associated injury compared with wild-type circTmem59. This interaction limited tRFdb-3026a-mediated destabilization of *Pbx1* mRNA, thereby enhancing PBX1-dependent *Cox2* transcription. Additionally, PGE2 promoted PBX1 nuclear accumulation through protein kinase A (PKA)-associated signaling, suggesting a positive feedback loop that reinforces *Cox2* expression. In SuHx mice, AAV9-mediated circTmem59 knockdown reduced right ventricular systolic pressure, right ventricular hypertrophy, and pulmonary vascular remodeling. These findings link circRNA–tRNA fragment crosstalk to the COX-2/PGE2 branch of AA metabolism and endothelial ferroptosis in PH.

**Graphical Abstract:** 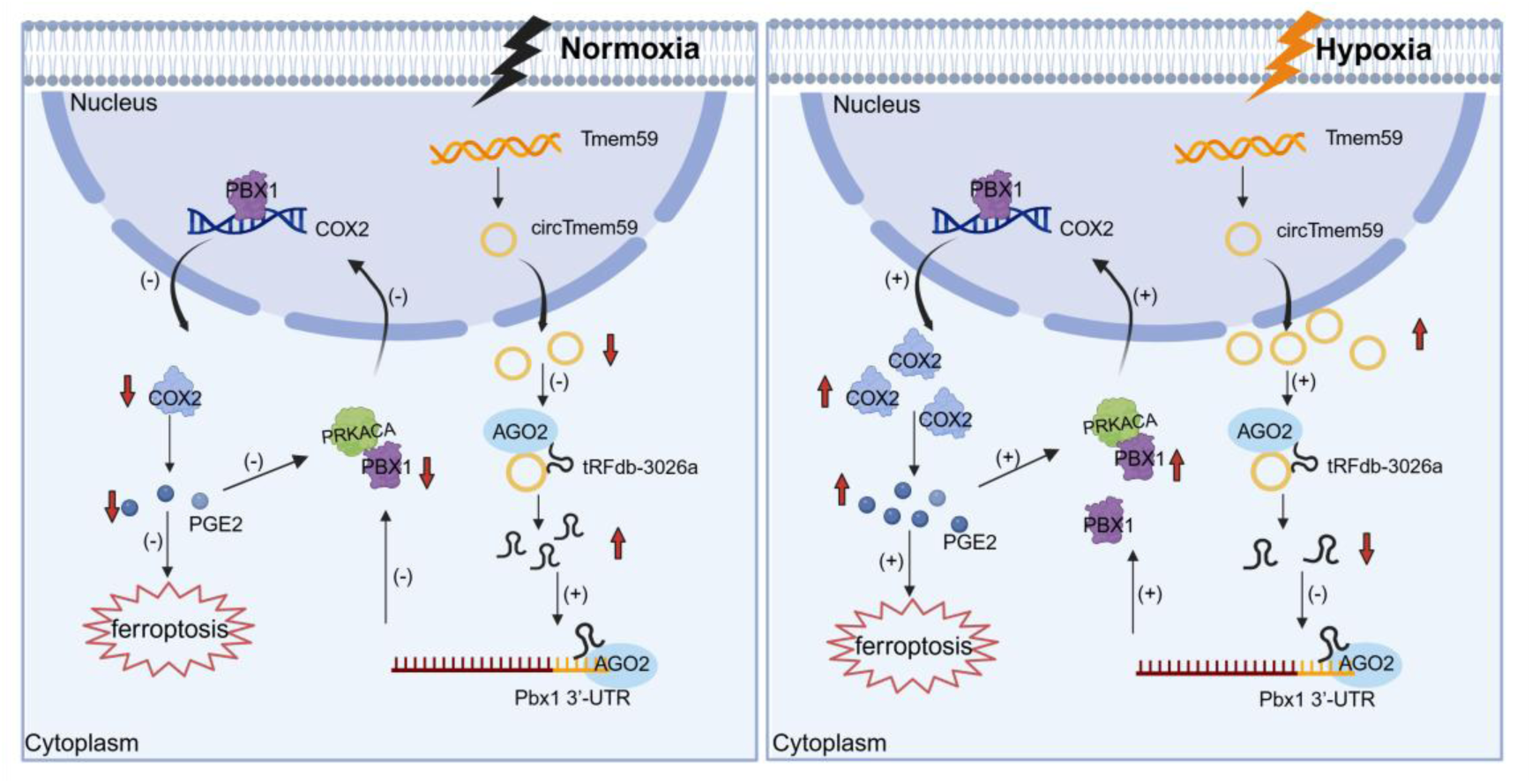

## Introduction

Pulmonary hypertension (PH) is a progressive disease of the pulmonary vasculature that causes prolonged elevation of pulmonary artery pressure and remodeling of the pulmonary vasculature (PVR), eventually leading to right ventricular failure and death[1–3]. Although targeted therapy has been developed, PH is still largely incurable and has a poor long-term prognosis; at present, the molecular mechanisms of PVR are not fully known. Pulmonary artery endothelial cell (PAEC) dysfunction is an initiating event of PVR and a pathological foundation for the development and progression of PH[4–6]. Ferroptosis is an iron-dependent form of regulated cell death driven by uncontrolled lipid peroxidation and loss of redox homeostasis[7]. Accumulating evidence indicates that ferroptosis is a critical driver of PH progression[8–10]. Markedly increased ferroptosis susceptibility has been shown in PAEC of both PH patients and animal models, thereby promoting endothelial injury and small-vessel remodelling[11]. However, under the condition of hypoxia—a key cause of PH—the upstream regulatory network for PAEC ferroptosis remains unknown. Arachidonic acid (AA), a major polyunsaturated fatty acid (PUFA), serves as a primary substrate for lipid peroxidation and a central determinant of ferroptosis susceptibility[12, 13]. AA released from membrane phospholipids is metabolized by the three main enzyme systems—cyclooxygenases, lipoxygenases, and cytochrome P450 enzymes—which together determine the metabolic path of AA[14]. Specific lipid mediators in these pathways regulate the susceptibility of cells to ferroptosis. Cyclooxygenase-2 (*Cox2*) is induced by hypoxia and inflammatory stress and participates in prostanoid synthesis from AA, linking lipid metabolism to inflammatory and redox responses[15–17]. Evidence links *Cox2* signaling to ferroptosis: *Cox2* is consistently induced in ferroptotic cells[18], and *Cox2*/prostaglandin signaling can either promote or inhibit ferroptosis depending on the disease model and cell type[19, 20]. Notably, *Cox2* upregulation is associated with PH pathogenesis[21, 22], but its role in hypoxia-induced endothelial ferroptosis has not been elucidated. Clarifying the role of AA metabolism in ferroptosis and its upstream regulation may provide new mechanistic insights and therapeutic targets for PH.

Circular RNAs (circRNAs) are a class of covalently closed circular non-coding RNAs (ncRNAs) generated by back-splicing[23], and function as regulators of cell proliferation, ferroptosis, and endothelial-to-mesenchymal transition, with critical roles in PH-associated PVR[24–26]. Candidate circRNAs were identified by analyzing public expression data from PH patients and non-PH controls. We then compared the corresponding human and mouse circRNA sequences and selected four candidates for testing in mPAECs. circTmem59 showed the largest increase in expression under hypoxia compared with normoxic controls and was selected for further study. tRNA-derived small RNAs (tsRNAs), including tRNA-derived fragments (tRFs) and tRNA halves, are another new type of small ncRNAs generated through the cleavage of mature or precursor tRNAs by specific endonucleases[27, 28]. tsRNAs participate in various pathological processes including oxidative stress, lipid metabolism, inflammatory activation, and cell death through mechanisms such as targeted mRNA degradation, translation modulation and competing endogenous RNA (ceRNA) activity[29–33], and their dysregulation has been associated with PH development. Notably, sequencing-based bioinformatic analyses in bovine embryos have suggested potential interactions between circRNAs and tsRNAs, pointing to a possible noncanonical RNA regulatory mechanism[34]. However, this interaction is supported by sequencing and bioinformatic evidence, and its functional relevance has not been experimentally validated in a disease model. Whether a circRNA–tsRNA axis connects AA metabolism to endothelial ferroptosis in PH remains an open question.

In this study, we investigated whether circTmem59 links RNA regulation to the *Cox2* branch of AA metabolism and endothelial ferroptosis in PH. We assessed circTmem59 expression and examined its function in PAECs and a mouse model of PH. Our results support a mechanism in which circTmem59 sequesters tRFdb-3026a to enhance PBX1-dependent *Cox2* expression and downstream PGE2 production. These findings link noncanonical RNA crosstalk to the *Cox2* branch of AA metabolism and endothelial ferroptotic injury in PH.

## Materials and methods

### Establishment of Hypoxic Pulmonary Hypertension Models and Lung Tissue Preparation

Adult male C57BL/6 mice (6–9 weeks old, 20–25 g) were obtained from the Laboratory Animal Center of the Second Affiliated Hospital of Harbin Medical University. All experimental protocols complied with the EU Directive 2010/63/EU and were approved by the Animal Ethics Committee of Harbin Medical University (Approval No: 20260611001). RNA-targeted antisense oligonucleotides (ASO) and adeno-associated virus serotype 9 (AAV9) were constructed and packaged by GeneChem (Shanghai, China). After 7 days of adaptation, 32 mice were randomly divided into four groups (n=8 per group): Normoxia+negative control (NC), Hypoxia+SU5416+NC, Hypoxia+SU5416+AAV9-ASO-circTmem59, and Hypoxia+SU5416+Beraprost sodium. The normoxia group was maintained under normoxic conditions. In the other three groups, hypoxic pulmonary hypertension was induced by exposure to hypoxia (10% O₂) for 3 weeks combined with weekly subcutaneous injections of Semaxanib (SU5416, HY 10374, MedChemExpress, 20 mg/kg). Following 3-week PAH modeling, the beraprost sodium group received intragastric administration of beraprost sodium (HY-13569A, MedChemExpress, 100ug/kg/day) for 21 days. Mice in the AAV9 intervention group were anesthetized with isoflurane and administered AAV9 vectors (1×10¹¹ genome copies in 20–30 μl HBSS) intranasally. All hypoxic mice were maintained under hypoxia for an additional 3 weeks and then reoxygenated for 1 week. Subsequently, they were euthanized by cervical dislocation, and tissues were immediately dissected. Right ventricular hypertrophy was assessed by the Fulton index [RV/(LV+S)], calculated as the ratio of right ventricular free wall weight to the combined weight of the left ventricle and interventricular septum.

### Right Heart Catheterization

Mice were anesthetized with an intraperitoneal injection of 2,2,2-tribromoethanol (Avertin JT0781, Beijing Jitian Biotechnology, 0.2mL/10g). A 1.2 French pressure catheter (Scisense Inc, USA) was inserted into the superior vena cava and advanced into the right ventricle. After signal stabilization, right ventricular systolic pressure (RVSP) was continuously recorded for at least 5 minutes. Data were acquired using a PowerLab physiological recording system (AD Instruments, Colorado Springs, CO) and analyzed with LabChart 8 software.

### Morphometric Analysis

Mouse lung tissues were fixed in 4% paraformaldehyde, paraffin-embedded, and sectioned at 5 μm. Hematoxylin and eosin (HE) and Masson’s trichrome staining were performed according to standard protocols (G1346, Solarbio). Images were acquired using a digital slide scanner.

### Cell culture and treatment

Cells were cultured in DMEM supplemented with 10% fetal bovine serum (FBS) and 1% penicillin–streptomycin, and maintained in a humidified incubator at 37 °C with 5% CO₂. For hypoxic exposure, cells were incubated in a hypoxic chamber with 3% O₂, 5% CO₂ and 92% N₂. All cells used in experiments were within passage 6.

### Cell transfection

PAECs were cultured to 60%–70% confluence. Small interfering RNAs (siRNAs) targeting circTmem59, *Cox2*, and *Pbx1*, overexpression plasmids, and tRFdb-3026a mimics and inhibitors were commercially synthesized with appropriate negative controls. Transfection was performed using Lipofectamine 2000 (Thermo Fisher Scientific) and X-treme transfection reagents (Roche) according to the manufacturers’ protocols. After 4–6 h, the medium was replaced with complete growth medium, and cells were incubated under normoxic or hypoxic conditions for 24 h prior to analysis.

### Public data analysis and cross-species selection of circRNA candidates

The plasma circRNA dataset GSE171827 was downloaded from GEO and included eight children with CHD-PAH and five children with CHD without PAH. The deposited normalized log2 expression data were analyzed using limma (version 3.60.6) in R (version 4.4.0), without further normalization or log transformation. The model included disease group and sex, with CHD without PAH as the reference group. Empirical Bayes moderated tests were used, and Benjamini–Hochberg adjustment was applied across all 13,617 probes. Candidates with a nominal P value <0.05 and |log_2_FC| ≥0.5 were selected for exploratory analysis, including both increased and decreased expression. Fold changes and model-based percentage changes from controls were calculated as 2^log2FC^ and 100 × (2^log2FC^− 1), respectively. Candidate probes were matched to circBase identifiers using the platform annotation and then searched in circBank. Human and mouse mature sequences were aligned using the Needleman–Wunsch algorithm, with scores of +2 for matches, −1 for mismatches and −2 per nucleotide for gaps. Sequence identity was calculated across the full alignment, including gaps. Candidates were retained if database records supported corresponding human and mouse back-splice sites, sequence annotations were consistent, the GEO probe matched across the human junction, and sequence identity was ≥90%. Sample details, complete probe statistics, screening decisions and sequence alignments are provided in Additional file 1.

### Prediction of circTmem59-binding tsRNAs

Potential circTmem59-binding tsRNAs were identified using consensus predictions from RNAhybrid and IntaRNA in tRFtarget. Mouse Tmem59 transcripts were searched with all available tsRNA types, sources and transcript regions included. The initial search used an interaction energy ≤−10 kcal/mol and a maximum complementary length ≥6 nt. Predicted target sequences were mapped to the mature mouse circTmem59 sequence (mmu_Tmem59_0008000; 317 nt), and only matching sites were retained. Candidates were retained if the same mapped site had an interaction energy ≤−19 kcal/mol and continuous pairing across positions 2–8 from the tsRNA 5′ end. These seven nucleotides were defined as the seed-like region for this analysis. Watson–Crick and G–U pairs were allowed, with no mismatches, unpaired nucleotides or bulges in this region. Records were grouped by tRF ID.

### Clinical Sample Collection

Plasma samples from patients with PH and control participants were obtained from the Fifth Affiliated Hospital of Harbin Medical University (Daqing, China). Total RNA was extracted from plasma using a plasma RNA extraction kit (B0901, HaiGene). Plasma levels of circTmem59 and tRFdb-3026a were quantified by RT-qPCR as described below.

### Reverse Transcription quantitative Polymerase Chain Reaction (RT-qPCR)

Total RNA was extracted using TRIzol reagent or a plasma RNA extraction kit (B0901, HaiGene), and reverse-transcribed using a kit (D0401, HaiGene). qPCR was performed on a LightCycler 480 II (Roche) with SYBR Green master mix (BG0014, BioGround). Relative expression was calculated using the 2^(−ΔΔCt) method. All experiments were performed in an RNase-free environment.

### Fluorescence In Situ Hybridization (FISH)

FISH was performed on cultured cells and paraffin-embedded tissue sections using a commercial kit (GenePharma). Cells were washed with PBS; sections were deparaffinized and pretreated according to the manufacturer’s protocol. Samples were hybridized with fluorescein-labeled probes overnight at 37 °C in a humidified chamber, counterstained with DAPI (C1002, Beyotime) after washing, and imaged using a Nikon Ti2 confocal microscope. All steps after probe addition were performed in the dark.

### Immunofluorescence Staining

Cells were fixed with 4% paraformaldehyde, permeabilized with 0.3% Triton X-100, and blocked with 3% bovine serum albumin (BSA). Cells were incubated with primary antibodies (1:100) overnight at 4 °C, followed by fluorescein-labeled secondary antibodies (Beyotime) for 2 h at 37 °C in the dark. Nuclei were counterstained with DAPI, and images were acquired using a Nikon Ti2 confocal microscope.

### Western Blot

Western blot was performed using standard protocols. Proteins were extracted in RIPA buffer, mixed with 5× loading buffer (P0015L, Beyotime), separated by SDS-PAGE, and transferred to NC membranes. After blocking and antibody incubation, bands were visualized with ECL and quantified with Quantity One.

### RNA Pull-Down Assays

RNA pull-down assays were performed using an RNA Pull-Down Kit (Bes5102, Bersinbio) for protein identification and an RNA Pull-Down Kit (JKR23004, Genecreate Biotech) for RNA–RNA interactions. Eluted complexes were analyzed by Western blot or RT-qPCR with triplicate technical replicates.

### RNA Immunoprecipitation (RIP)

RIP assays were performed using a commercial kit (Bes5101, Bersinbio). Target proteins were immunoprecipitated with specific antibodies, and enriched RNAs were extracted, reverse-transcribed, and analyzed by RT-qPCR. β-Actin and U6 served as internal controls for mRNAs/circRNAs and small RNAs, respectively. All steps were performed using RNase-free reagents on ice or at 4°C.

### Coimmunoprecipitation (Co-IP)

Co-IP assays were performed using a commercial kit (P2179S, Beyotime). Cell lysates were pre-cleared with normal IgG and Protein A+G magnetic beads, then incubated with antibodies overnight at 4°C. Protein A+G magnetic beads were added for 1–3 h. Immunoprecipitates were collected, washed, boiled in loading buffer, and analyzed by Western blot.

### Chromatin Immunoprecipitation Assay (ChIP)

Cells were fixed with 1% formaldehyde, and cross-linking was quenched with glycine. After lysis and sonication, chromatin was incubated overnight at 4°C with magnetic beads conjugated to either PBX1 antibody (18204-1-AP, Proteintech) or Flag antibody (AF2852, Beyotime). Complexes were collected, washed, and DNA was purified using a commercial kit (D0033, Beyotime). Target enrichment was assessed by qPCR.

### Bioinformatics Analysis

Candidate circRNA sequences were retrieved from circpedia and circBank. Secondary structures were predicted using RNAfold. Proteins potentially interacting with circTmem59 were predicted using catRAPID and RPISeq. GO and KEGG enrichment analyses were performed using DAVID, and protein–protein interactions were analyzed using STRING. RNA–protein and RNA–RNA docking was performed using HDOCK and HNADOCK.

### Molecular Dynamics

RNA secondary structures of circTmem59 and tRFdb-3026a were predicted with RNAfold, 3D-modeled with RNAstructure and RNAcomposer, and docked with HNADOCK. All-atom MD simulations of the complex were performed in GROMACS (AMBER ff99bsc0 force field): after solvation in TIP3P water, neutralization, and equilibration, 100-ns production runs were conducted at 300 K and 1 bar. Trajectories were analyzed for RMSD, Rg, hydrogen-bond number, and free-energy landscape using GROMACS built-in modules.

### RNase R treatment

RNase R treatment was performed to verify circRNA circularity. Total RNA was incubated with RNase R (R7092S, Beyotime, 3–4 U/μg RNA) at 37 °C for 15 min, with untreated RNA as control. circRNA resistance was assessed by RT-qPCR.

### Actinomycin D assay

Cells were treated with 2 μg/mL actinomycin D (HY-17559, MCE) or vehicle and collected at 0, 4, 8, and 12 h. RNA was extracted and analyzed by RT-qPCR. Half-lives were calculated from decay curves.

### Nuclear and cytoplasmic protein extraction

Nuclear and cytoplasmic proteins were extracted using a commercial kit (P0027, Beyotime).

### Dual-Luciferase Reporter Assay

Dual-luciferase reporter assays were performed using a kit (RG027, Beyotime). Cells in 24-well plates were transfected with wild-type (wt) or mutant (mut) reporter vectors at 70%–80% confluence. After 24 h, cells were lysed with kit-provided buffer, and Firefly and Renilla activities were measured. Relative activity was normalized to Renilla.

### Statistical Analysis

Data normality and variance homogeneity were assessed with the Shapiro-Wilk and Brown-Forsythe tests, respectively. For data meeting these assumptions, the independent samples t-test (two groups) or one-way ANOVA (multiple groups) followed by Tukey’s post hoc test was used; for experiments involving two independent variables, two-way ANOVA followed by Šídák’s multiple comparisons test was used.

For data violating these assumptions, the Mann-Whitney U test (two groups) or Kruskal-Wallis H test (multiple groups) was applied, followed by Dunn’s post hoc test where appropriate. All tests were two-sided, and P < 0.05 was considered statistically significant.

## Results

### Expression profiling and characterization of hypoxia-responsive circTmem59

We analyzed the plasma circRNA dataset GSE171827, which included eight children with CHD-PAH and five children with CHD without PAH. The sex-adjusted analysis identified 48 probes that met the exploratory criteria of nominal P <0.05 and |log2FC| ≥0.5 (Figure S1A). We checked circRNA identifiers, database-supported human–mouse matches, and full-length sequences to select four candidates: circPlpp4, circWwp2, circRasa2 and circTmem59 (Figure 1A–C; Figure S1B). Full-cohort and sex-stratified analyses and the complete exploratory candidate set are provided in Additional file 1. The four mouse candidates were then assessed under normoxia and hypoxia. circTmem59 showed the largest observed increase under hypoxia and was selected for further study (Figure 1D). Bioinformatics analysis revealed high conservation of circTmem59 between human and mouse (Figure 1E). The GEO probe matched across the human back-splice junction (BSJ), linking the expression signal to the selected human circTmem59. The circular structure of circTmem59 was confirmed by Sanger sequencing of the back-splice junction (Figure 1F). RNase R treatment demonstrated that circTmem59—amplified by divergent primers—was resistant to digestion, whereas the linear transcript lincTmem59, amplified by convergent primers, was readily degraded. Furthermore, circTmem59 was detected only in cDNA, not in genomic DNA (gDNA), confirming its identity as a circular RNA (Figure 1G). Actinomycin D assays showed that circTmem59 had a significantly longer half-life than lincTmem59, indicating that its circular conformation confers enhanced stability (Figure 1H). CircTmem59 expression increased after 24 and 48 h of hypoxia in PAECs, with no significant difference between these time points (Figure 1I). Tissue-specific expression analysis showed that circTmem59 was significantly upregulated specifically in hypoxic lung tissues (Figure 1J). Cell type-specific analysis revealed that circTmem59 was significantly upregulated in both mouse and human PAECs under hypoxic conditions (Figure 1K-L), but not in mouse pulmonary artery smooth muscle cells (mPASMCs) (Figure 1M). Notably, circTmem59 was also markedly elevated in the plasma of patients with pulmonary hypertension, indicating its clinical relevance (Figure 1N). Nuclear/cytoplasmic fractionation and FISH revealed that circTmem59 predominantly localized to the cytoplasm (Figure 1O-P).

**Figure 1.**
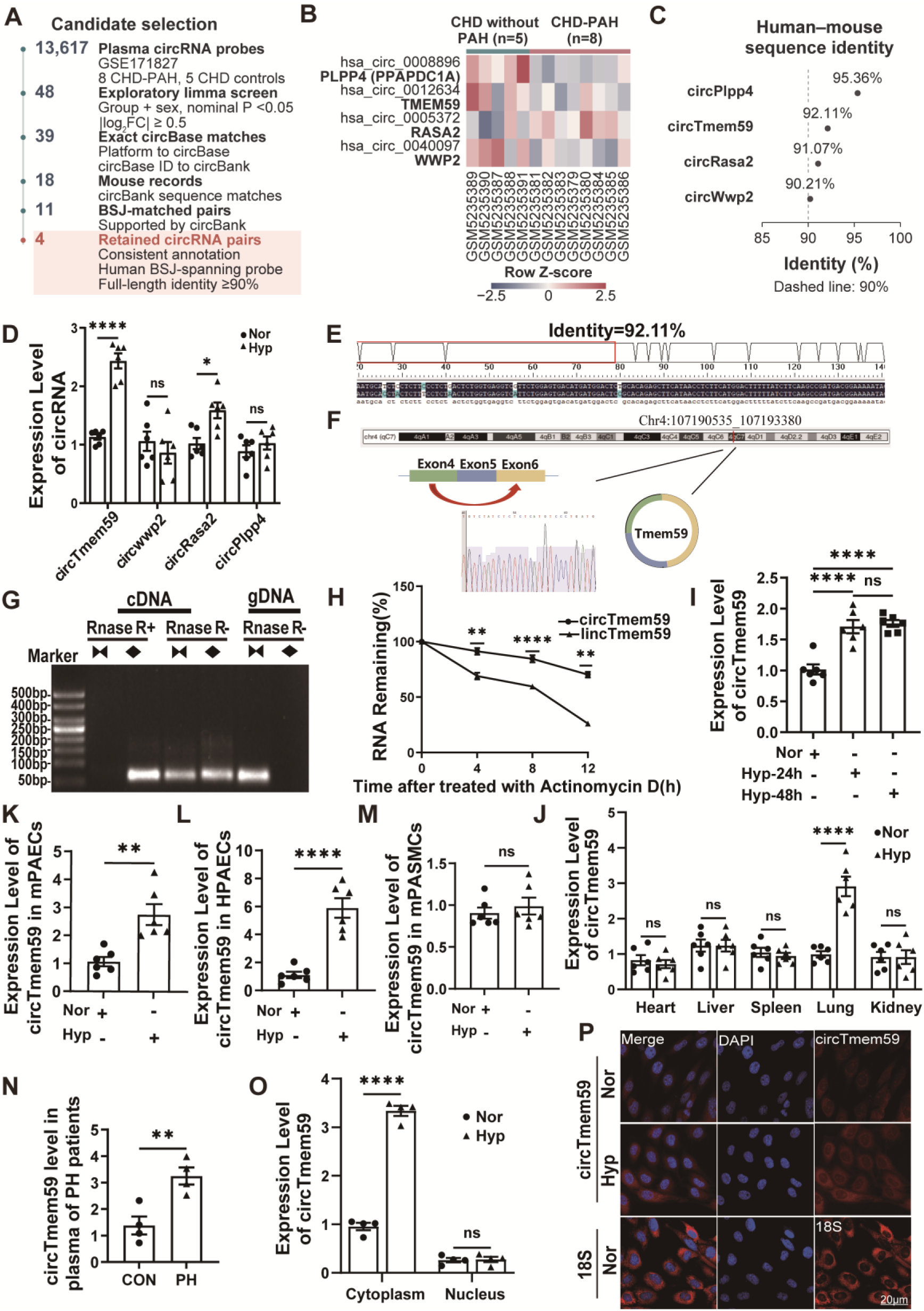
Expression profiling and characterization of hypoxia-responsive circTmem59. (A) Workflow for selecting circRNA candidates using GSE171827 and human–mouse sequence comparisons. (B) Heatmap of the four selected human circRNAs. Colors indicate row-standardized Z-scores, with display limits of −2.5 and 2.5. (C) Full-length sequence identity between the four human and mouse circRNA pairs. The dashed line marks the 90% cutoff. (D) RT-qPCR validation of the 4 candidate circRNAs in mPAECs under normoxia and hypoxia. Hyp indicates hypoxia; Nor, normoxia. (E) Sequence conservation analysis of circTmem59 between human and mouse. (F) Sanger sequencing and bioinformatic prediction confirmed the back-splice junction and parental origin of circTmem59. (G) RNase R resistance assay with PCR amplification of circTmem59 (divergent primers) and linearTmem59 (convergent primers) using cDNA and gDNA templates. (H) RT-qPCR analysis of circTmem59 and Tmem59 mRNA stability at 0, 4, 8, and 12 h after Actinomycin D treatment, (n=6). (I) RT-qPCR analysis of circTmem59 expression in mPAECs under normoxic and hypoxic conditions for 24 and 48 h, (n=6). (J) RT-qPCR analysis of circTmem59 expression in lung, heart, liver, kidney, and spleen under normoxic and hypoxic conditions, (n=6). (K-M) RT-qPCR analysis circTmem59 in mPAECs, HPAECs, mPASMCs under normoxia and hypoxia, (n=6). (N) RT-qPCR analysis of circTmem59 levels in plasma from control donors (CONs) and patients with PH, (n=4). (O–P) Subcellular localization of circTmem59 in mPAECs. (O) Quantification of circTmem59 in cytoplasmic and nuclear fractions by nuclear-cytoplasmic RNA fractionation and RT-qPCR, (n=4). (P) Representative FISH images showing circTmem59 (red) and 18S cytoplasmic positive control (red) in mPAECs. Nuclei were counterstained with DAPI (blue). Scale bars, 20μm. Data are presented as mean ± SEM. ns, not significant; *P < 0.05, **P < 0.01, ***P < 0.001, ****P < 0.0001.

### CircTmem59 promotes SuHx-induced PAH in vivo and mPAECs ferroptosis in vitro

To investigate the role of circTmem59 in hypoxic pulmonary hypertension (HPH), siRNAs and overexpression plasmids targeting circTmem59 were designed, and their efficiency was validated (Figure S2B-C). Notably, si-circTmem59 did not affect linear Tmem59 or host gene *Tmem59* mRNA expression, confirming its specific targeting (Figure S2D-E). Given the involvement of its host gene Tmem59 in cell death pathways, we first investigated whether circTmem59 promotes hypoxia-induced cell death. LDH release assays showed that circTmem59 silencing reduced hypoxia-induced cell injury (Figure S2F). To assess the involvement of different cell death pathways, circTmem59-overexpressing mPAECs were treated with ferroptosis (ferrostatin-1, Fer-1), apoptosis (Z-VAD-FMK), or autophagy (3-methyladenine) inhibitors. Both Fer-1 and Z-VAD-FMK significantly reduced LDH release compared with circTmem59 overexpression alone, whereas 3-methyladenine had no significant effect. LDH release was also significantly lower in the Fer-1 group than in the Z-VAD-FMK group (Figure S2G). Further validation revealed that GPX4 expression was significantly downregulated in hypoxic mPAECs, providing preliminary evidence of ferroptosis-associated changes (Figure S2A). FerroOrange staining and ferrous iron assay revealed that circTmem59 knockdown attenuated hypoxia-induced ferrous iron accumulation (Figure 2A-B). Moreover, si-circTmem59 reduced Malondialdehyde (MDA) levels (Figure 2C) and restored Glutathione (GSH) content (Figure 2D). Western blot analysis showed that circTmem59 knockdown reversed hypoxia-induced downregulation of SLC7A11 and GPX4 and upregulation of NOX2 (Figure 2E). To investigate the in vivo role of circTmem59, we established a SuHx-induced PAH mouse model and AAV9-ASO-circTmem59 for targeted knockdown with beraprost sodium as a positive control. RT-qPCR confirmed that circTmem59 was upregulated in the lungs of PAH mice, and its expression was effectively reduced by AAV9-ASO-circTmem59, but unaffected by beraprost sodium (Figure S2H). Similarly, circTmem59 was found to be upregulated in mouse plasma of PAH, and its expression was downregulated following delivery of AAV9-ASO-circTmem59 (Figure S2I). CircTmem59 knockdown downregulated NOX2 and upregulated SLC7A11 and GPX4 in lung tissues (Figure 2F), and similarly modulated the levels of MDA, GSH, and ferrous iron in lung tissues as observed in cells (Figure S2J-L). FISH demonstrated the endothelial localization of circTmem59 via colocalization with CD31 (Figure S2M). Hemodynamically, circTmem59 knockdown reduced RVSP and RVH (Figure 2G-H) and increased PAAT and PA VTI (Figure S2N). Histologically, H&E and Masson staining showed attenuated pulmonary vascular wall thickening and perivascular fibrosis in the knockdown group (Figure 2I–J). Together, circTmem59 silencing reduced ferroptosis-associated changes in hypoxic mPAECs and improved pulmonary vascular pathology in SuHx mice.

**Figure 2.**
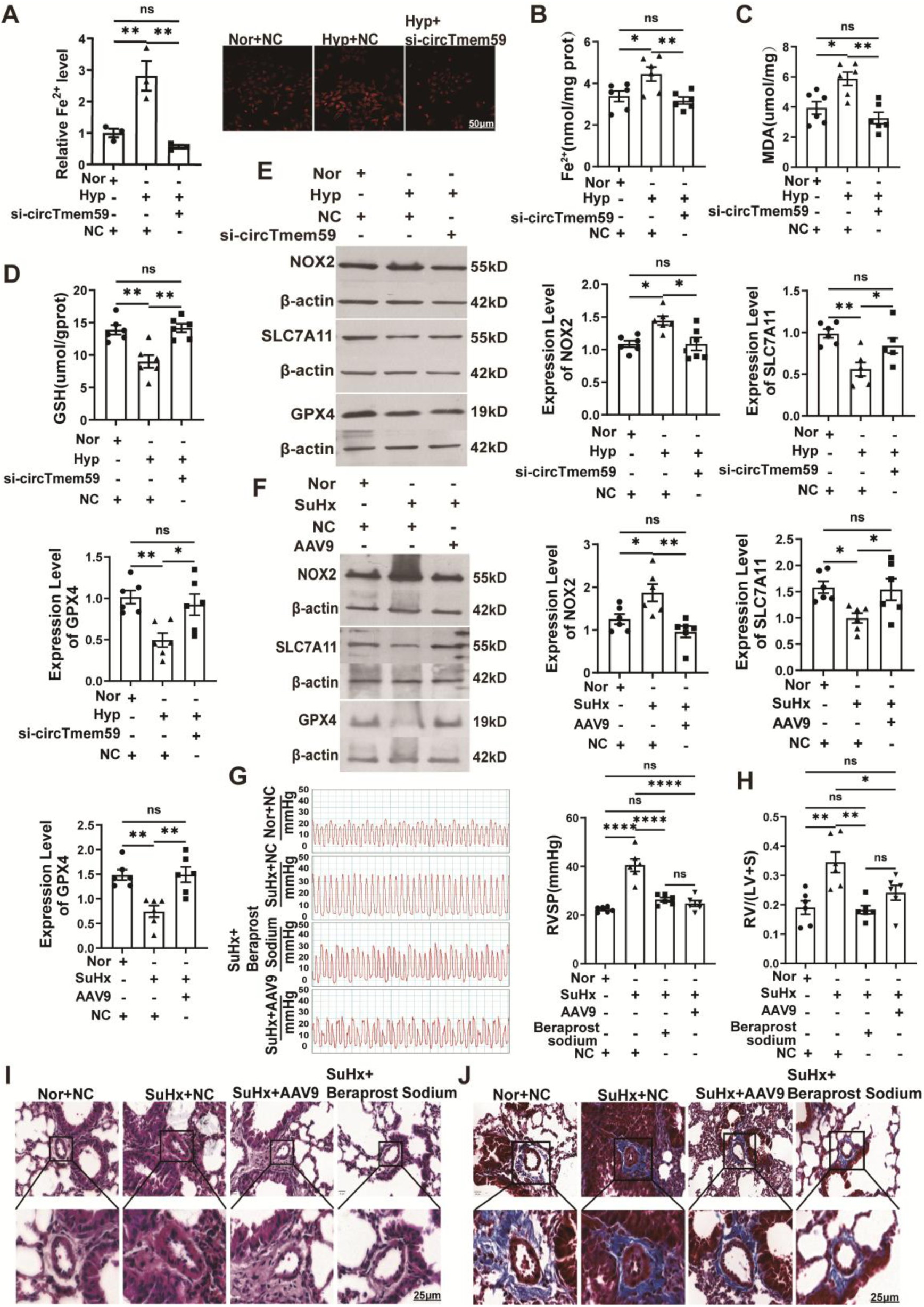
circTmem59 promotes ferroptosis in mPAECs in vitro and SuHx-induced PAH in vivo (A) Quantification of relative fluorescence intensity (left) and representative FerroOrange staining images (right) in mPAECs under normoxia, hypoxia, and hypoxia with si-circTmem59, (n=3). Hyp, hypoxia; Nor, normoxia. Scale bar, 50μm. (B-D) Quantification of intracellular ferrous iron, MDA and GSH levels in hypoxic mPAECs transfected with si-circTmem59, (n=6). (E) Representative Western blots and quantification of SLC7A11, GPX4 and NOX2 in hypoxic mPAECs transfected with si-circTmem59, (n=6). (F) Representative Western blots and quantification of SLC7A11, GPX4, and NOX2 in hypoxic mouse lung tissues from mice treated with AAV9-ASO-circTmem59, (n=6). SuHx, Sugen plus hypoxia; Nor, normoxia; AAV9, AAV9-ASO-circTmem59. (G) Representative tracings (left) and quantification (right) of right ventricular systolic pressure (RVSP) in SuHx mice treated with AAV9-ASO-circTmem59, (n=6). (H) RVH index analysis showing the changes in the SuHx mice treated with AAV9-ASO-circTmem59, (n=6). (I-J) Representative images of H&E staining and Masson staining of the small pulmonary arteries in the SuHx mice treated with AAV9-ASO-circTmem59, (n=6). Scale bars, 25µm. Data are presented as mean ± SEM. ns, not significant; *P < 0.05, **P < 0.01, ***P < 0.001, ****P < 0.0001.

### CircTmem59 regulates the *Cox2* branch of AA metabolism and endothelial ferroptosis

To elucidate how circTmem59 induces ferroptosis in mPAECs, we performed bioinformatics analysis to identify its interacting proteins. Kyoto Encyclopedia of Genes and Genomes (KEGG) pathway enrichment analysis revealed enrichment of the predicted proteins in fatty acid metabolism and ferroptosis pathways (Figure S3A). Given that AA is a central component of PUFA metabolism and a critical substrate for ferroptotic lipid peroxidation, targeted AA metabolomics was performed. Quality control assessment showed RSDs (Relative Standard Deviation) below 0.3 for all detected metabolites, confirming data reliability (Figure 3A). Targeted metabolomic profiling showed higher cellular AA abundance in hypoxic mPAECs transfected with si-circTmem59 than in normoxic controls, suggesting a possible role for circTmem59 in regulating cellular AA levels (Figure 3B-C). No significant changes were observed in the characteristic products of the lipoxygenase (LOX) pathway, including 12(S)-Hydroxyeicosatetraenoic Acid (12(S)-HETE) and 15(S)-Hydroxyeicosatetraenoic Acid (15(S)-HETE), nor in the cyclooxygenase (COX) pathway product prostaglandin F2α (PGF2α) (Figure S3B-D). As part of the targeted metabolomic analysis, we also measured DHA and 13(S)-HODE to assess other PUFA-related changes. Their levels were higher in hypoxic mPAECs transfected with si-circTmem59 than in normoxic control cells (Figure S3E–F). Given the established role of AA metabolism in lipid peroxidation and ferroptosis, we next examined enzymes involved in AA metabolism. Under hypoxia, circTmem59 silencing did not significantly alter *Alox15* or *Cyp1a1* mRNA levels (Figure S3G–H) or NADPH–cytochrome P450 reductase (CPR) activity (Figure 3D). Treatment with nordihydroguaiaretic acid (NDGA), a LOX inhibitor, reduced MDA levels under hypoxia (Figure 3E). In NDGA-treated hypoxic mPAECs, MDA levels were higher following circTmem59 overexpression than with NDGA treatment alone (Figure 3F). We next examined the COX branch of AA metabolism. circTmem59 knockdown reduced *Cox2* expression at both the mRNA (Figure 3G–H) and protein levels in vitro and in vivo (Figure 3I–J), without significantly altering *Cox1* mRNA levels (Figure S3I). Consistently, ELISA revealed a marked reduction in PGE2, a key *Cox2* product (Figure 3K). These findings implicate *Cox2*-dependent AA metabolism in circTmem59-associated ferroptotic injury. To validate the role of the *Cox2*/PGE2 axis in mPAECs ferroptosis, *Cox2* overexpression and knockdown were performed (Figure S3J-K). Knockdown of *Cox2* attenuated hypoxia-induced ferroptosis, as shown by diminished FerroOrange staining and reduced MDA content, restored GSH levels and decreased ferrous iron levels (Figure S3L-O). CircTmem59 regulated PGE2 production in a *Cox2*-dependent manner (Figure 3K). Pranoprofen, a COX inhibitor that can suppress PGE2 synthesis, reduced ferrous iron and MDA levels, increased GSH levels, and reversed the changes in NOX2, SLC7A11 and GPX4 expression under hypoxia (Figure 3L, S3P-S). *Cox2* overexpression restored PGE2 production and reversed the effects of circTmem59 silencing on ferroptosis-related markers. Pranoprofen attenuated Cox2-induced changes in ferroptosis markers (Figure 3K, M– Q). Together, these findings support a role for *Cox2* in circTmem59-mediated regulation of ferroptosis and suggest that PGE2 may contribute to this process.

**Figure 3.**
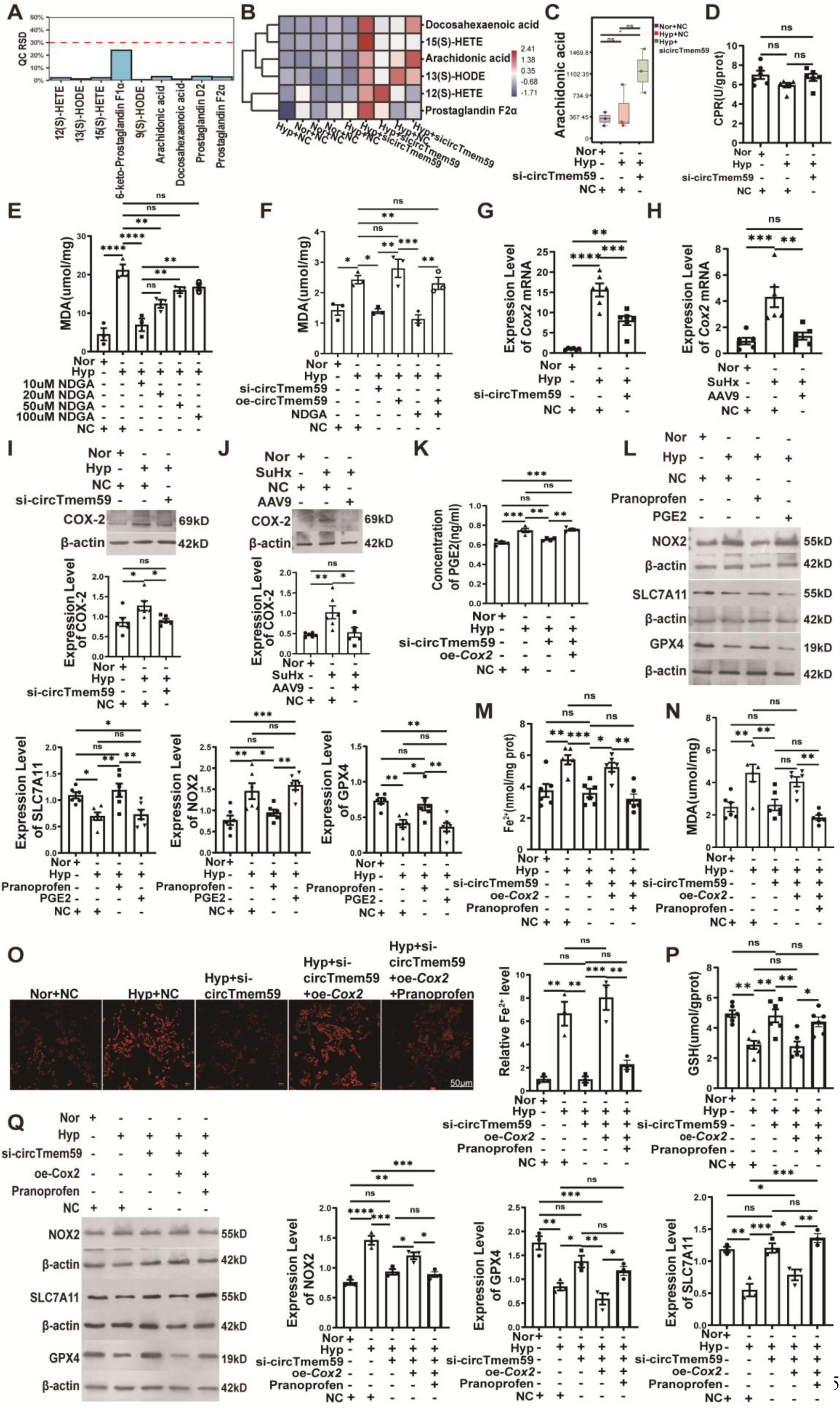
circTmem59 regulates the *Cox2* branch of AA metabolism in hypoxic mPAECs. (A) RSD of detected metabolites in quality control samples for targeted AA (Arachidonic Acid) metabolomics. (B) Heatmap of relative metabolite abundance in the Nor + NC, Hyp + NC and Hyp + si-circTmem59 groups. (C) AA quantification in hypoxic mPAECs transfected with si-circTmem59 (n=3). (D) CPR activity assay in hypoxic mPAECs transfected with si-circTmem59, (n=6). (E) MDA content in mPAECs under normoxia, hypoxia, and hypoxia treated with 10, 20, 50, or 100 μM NDGA, (n=3). (F) MDA quantification in mPAECs under normoxia/hypoxia, transfected with si-circTmem59 or oe-circTmem59, with NDGA treatment (n=3). (G) *Cox2* mRNA levels in hypoxic mPAECs with si-circTmem59 (n=6). (H) *Cox2* mRNA levels in lung tissues from SuHx-induced PAH mice treated with AAV9-ASO-circTmem59 (n=6). (I) Representative Western blot and quantification of the COX-2 expression in hypoxic mPAECs with si-circTmem59, (n=6). (J) Representative Western blot and quantification of the COX-2 expression in lung tissues from SuHx-induced PAH mice treated with AAV9-ASO-circTmem59, (n=6). (K) ELISA quantification of PGE2 in hypoxia mPAECs transfected with si-circTmem59 or oe-*Cox2*, (n=6). (L) Representative Western blots and quantification of NOX2, GPX4 and SLC7A11 in hypoxic mPAECs treated with PGE2 or Pranoprofen, (n=6). (M-N) Intracellular ferrous iron and MDA levels in hypoxic mPAECs transfected with si-circTmem59 or oe-*Cox2*, with pranoprofen treatment (n=6). (O) Representative FerroOrange staining images (left) and relative fluorescence intensity (right) in hypoxic mPAECs transfected with si-circTmem59 or oe-*Cox2* and treated with Pranoprofen, (n=3). Scale bar, 50μm. (P) Quantification of GSH in hypoxic mPAECs transfected with si-circTmem59 or oe-*Cox2* and treated with Pranoprofen, (n=6). (Q) Representative Western blots and quantification of NOX2, SLC7A11 and GPX4 in hypoxic mPAECs transfected with si-circTmem59 or oe-Cox2 and treated with Pranoprofen, (n=3). Data are presented as mean ± SEM. ns, not significant; *P < 0.05, **P < 0.01, ***P < 0.001, ****P < 0.0001.

### CircTmem59 promotes ferroptosis by sequestering tRFdb-3026a through a specific binding site

The preceding experiments showed that circTmem59 drives hypoxia-induced ferroptosis in mPAECs via the *Cox2*/PGE2 axis. Given that *Cox2* is the rate-limiting enzyme for PGE2 synthesis, we explored how circTmem59 regulates *Cox2*. Functional validation confirmed that circTmem59 upregulated *Cox2* at both mRNA and protein levels. As circTmem59 is predominantly cytoplasmic, direct transcriptional regulation of *Cox2* was considered unlikely. Actinomycin D assays showed that circTmem59 did not alter the half-life of *Cox2* mRNA, excluding direct modulation of mRNA stability (Figure S4A). RNA pull-down assays showed no direct interaction between circTmem59 and COX-2 protein, providing no evidence of a direct interaction under the assay conditions (Figure S4E). These findings do not support direct regulation of *Cox2* by circTmem59, suggesting an indirect mechanism. GO enrichment analysis of circTmem59-interacting proteins revealed significant enrichment in “RNA binding,” “RNA silencing,” and “RISC complex assembly pathways” (Figure S4B). RIP and RNA pull-down assays confirmed the interaction between circTmem59 and AGO2, consistent with a potential AGO2-associated RNA regulatory mechanism. (Figure S4C). Subsequent analysis was performed to determine whether circTmem59 exerts its biological effects through tsRNA targeting. To identify tsRNAs that could bind circTmem59, consensus predictions from RNAhybrid and IntaRNA in tRFtarget were mapped to the mature circTmem59 sequence. Four candidates meeting the energy and seed-pairing criteria, tRFdb-1016, tRFdb-3048a, tRFdb-5018b and tRFdb-3026a, were selected for RT-qPCR analysis (Figure 4A-B). Among the four tested candidates, tRFdb-3026a showed the largest decrease in expression under hypoxia. tRFdb-3026a was predicted to originate from the T-loop of tRNA-Ser-CGA-1-1 (Figure S4F). Furthermore, tRFdb-3026a levels were markedly reduced in the plasma of PH patients compared with healthy controls (Figure 4C). Under hypoxic conditions, circTmem59 knockdown reversed tRFdb-3026a downregulation (Figure 4D). Agarose gel electrophoresis of the tRFdb-3026a RT-PCR product showed a single band (Figure S4G). FISH and cytoplasmic/nuclear RNA separation assays showed that tRFdb-3026a predominantly localized to the cytoplasm of mPAECs (Figure S4H-I) and colocalized with the endothelial marker CD31 in lung tissues (Figure S4J). In vivo, tRFdb-3026a expression was decreased in both plasma and lung tissues of SuHx-induced PAH mouse models, and this reduction was rescued by circTmem59 silencing (Figure S4K-L). RIP and RNA pull-down confirmed the association of tRFdb-3026a with AGO2 (Figure S4D). The direct interaction between circTmem59 and tRFdb-3026a was confirmed. Molecular dynamics simulations showed that the circTmem59–tRFdb-3026a complex remained stable (Figure 4E-I). Wild-type and binding-site-mutated circTmem59 overexpression plasmids were constructed. Dual-luciferase reporter assays confirmed the specific binding between circTmem59 and tRFdb-3026a (Figure 4J). RNA FISH revealed cytoplasmic colocalization of circTmem59 and tRFdb-3026a in mPAECs (Figure 4K). RNA–RNA pull-down showed greater enrichment of tRFdb-3026a with wild-type circTmem59 than with the binding-site mutant (Figure 4L), supporting the involvement of the predicted binding site in the circTmem59–tRFdb-3026a interaction. We verified the overexpression efficiency of tRFdb-3026a mimics and the knockdown efficiency of tRFdb-3026a inhibitors (Figure S4M). Ferroptosis markers, including FerroOrange staining, ferrous iron measurement/ MDA/ GSH, and Western blot analysis of ferroptosis-related proteins, showed that tRFdb-3026a mimics alleviated hypoxia-induced ferroptosis (Figure S4N-R). Further rescue experiments included ferroptosis-related proteins by Western blot (Figure 4N), measured the levels of GSH, ferrous iron and MDA (Figure S4S–U), and performed FerroOrange staining (Figure S5A). Combined treatment with si-circTmem59 and tRFdb-3026a inhibitor reversed the changes in ferroptosis-related markers induced by si-circTmem59 alone under hypoxia, supporting the involvement of tRFdb-3026a in the ferroptosis-associated effects of circTmem59 in mPAECs. Additionally, tRFdb-3026a inhibition restored *Cox2* mRNA and protein levels (Figure 4M-N), as well as PGE2 levels, in circTmem59-silenced cells (Figure S4V). RT-qPCR demonstrated that intracellular tRFdb-3026a levels were elevated in cells overexpressing binding site-mutated circTmem59 compared with cells overexpressing wild-type circTmem59 (Figure 4O). Moreover, cells overexpressing binding-site-mutated circTmem59 showed less ferroptosis-associated injury than those overexpressing wild-type circTmem59, supporting a role for this binding site in circTmem59-mediated regulation of ferroptosis. (Figure 4P, S5B-E). Collectively, the reporter, RNA pull-down, and tRFdb-3026a rescue experiments support a sequence-specific interaction between circTmem59 and tRFdb-3026a and its contribution to ferroptotic injury in hypoxic mPAECs.

**Figure 4.**
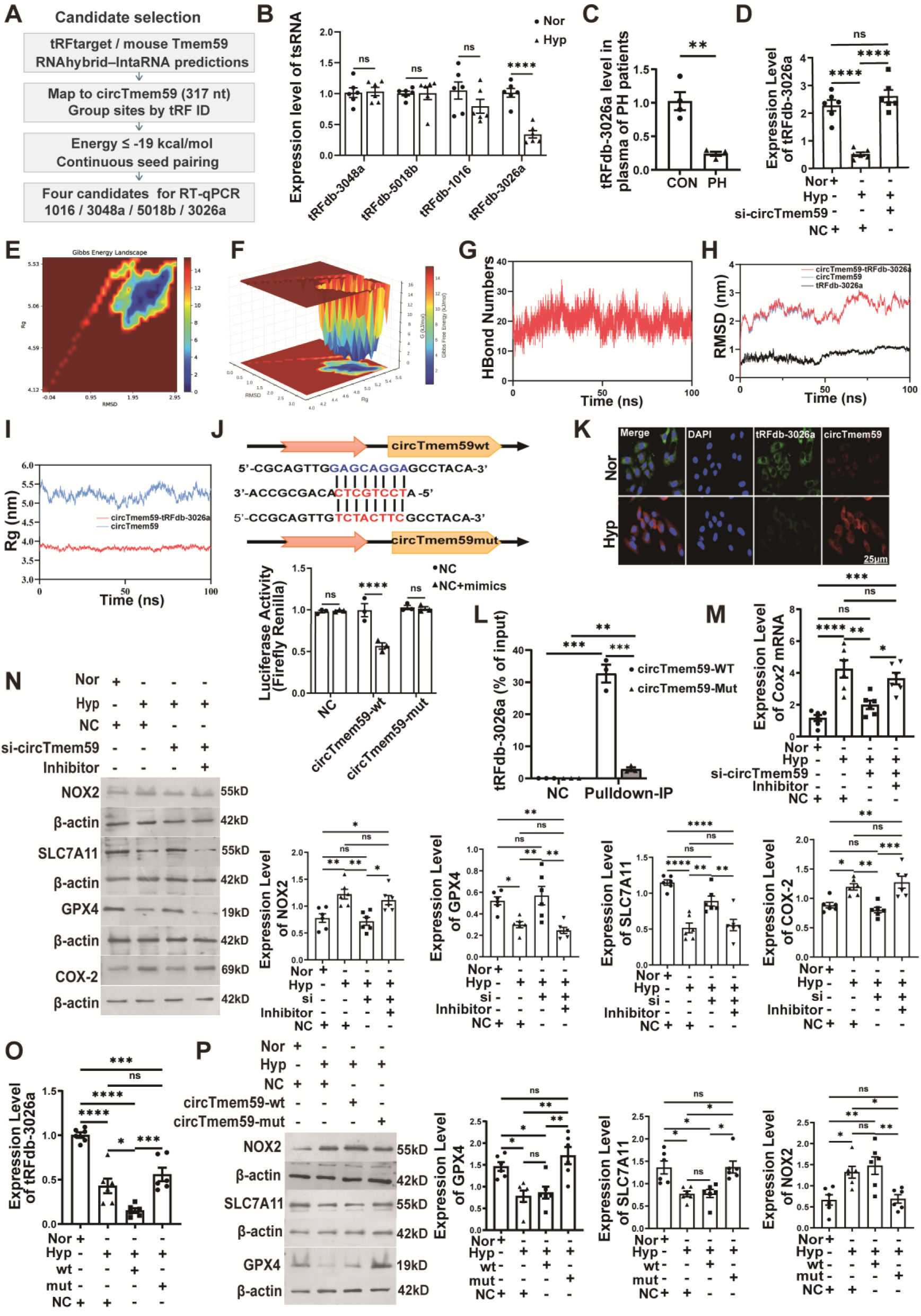
circTmem59 drives mPAEC ferroptosis via sequence-specific sponging of tRFdb-3026a. (A) Selection of predicted circTmem59-binding tsRNAs using RNAhybrid – IntaRNA consensus predictions from tRFtarget. (B) RT-qPCR analysis of tRFdb-3048a, tRFdb-5018b, tRFdb-1016 and tRFdb-3026a in normoxic and hypoxic mPAECs, (n=6). (C) RT-qPCR analysis of tRFdb-3026a levels in plasma from control donors (CONs) and patients with PH, (n=4). (D) tRFdb-3026a levels in hypoxic mPAECs transfected with si-circTmem59 (n=6). (E–I) Molecular dynamics simulation analysis of the circTmem59–tRFdb-3026a complex. E) Free energy landscape of the circTmem59–tRFdb-3026a complex. F) Three-dimensional representation of the free energy landscape. G) Hydrogen bond numbers between circTmem59 and tRFdb-3026a during the 100-ns MD simulation. H) RMSD of the circTmem59–tRFdb-3026a complex, circTmem59, and tRFdb-3026a during the 100-ns simulation. I) Radius of gyration (Rg) of circTmem59 and tRFdb-3026a over the 100-ns MD simulation. (J) Dual-luciferase reporter assay of circTmem59-wt/mut co-transfected with NC or tRFdb-3026a mimics (n=3). (K) Representative FISH images showing the co-localization of tRFdb-3026a (green) and circTmem59 (red) in mPAECs under normoxia and hypoxia (n=3). Nuclei were counterstained with DAPI (blue). Scale bars, 25μm. (L) RNA–RNA pull-down assay with wild-type/mutant circTmem59 probes, detected by RT-qPCR for tRFdb-3026a (n=3). (M) RT-qPCR analysis of *Cox2* in hypoxic mPAECs transfected with si-circTmem59 or inhibitor, (n=6). Inhibitor indicates tRFdb-3026a inhibitor. (N) Representative Western blots and quantification of NOX2, GPX4, SLC7A11, COX2 in hypoxic mPAECs transfected with si-circTmem59 or inhibitor, (n=6). Inhibitor indicates tRFdb-3026a inhibitor. (O) RT-qPCR analysis of tRFdb-3026a in mPAECs overexpressing circTmem59 wt or mut under normoxia and hypoxia, (n=6). wt, circTmem59 wild-type; mut, circTmem59 with mutated tRFdb-3026a binding site. (P) Western blot analysis and quantification of NOX2, GPX4, and SLC7A11 in mPAECs under normoxia, hypoxia, and hypoxia with circTmem59-wt or circTmem59-mut, (n=6). Data are presented as mean ± SEM. ns, not significant; *P < 0.05, **P < 0.01, ***P < 0.001, ****P < 0.0001.

### tRFdb-3026a targets *Pbx1* mRNA to negatively regulate *Cox2* transcriptional activation

To determine how tRFdb-3026a regulates *Cox2*-driven ferroptosis, we first investigated the effect of tRFdb-3026a on *Cox2* expression in hypoxic mPAECs. RT-qPCR revealed that tRFdb-3026a mimics downregulated *Cox2* mRNA levels (Figure S6A), prompting us to determine whether this reduction resulted from transcriptional repression or enhanced mRNA degradation. Actinomycin D chase revealed that tRFdb-3026a overexpression did not change the degradation rate of *Cox2* mRNA, suggesting that the reduction in Cox2 mRNA was not explained by accelerated mRNA decay (Figure S6B). Nucleocytoplasmic fractionation showed that tRFdb-3026a is predominantly localized in the cytoplasm of mPAECs, suggesting that it regulates *Cox2* transcription indirectly via cytoplasmic targets rather than through direct binding to the *Cox2* promoter. To identify the mediating factor, we predicted the target genes of tRFdb-3026a using the tRFtarget database and performed GO enrichment analysis via DAVID. Target genes were enriched in GO terms related to transcription regulation, including positive regulation of RNA polymerase II-mediated transcription, DNA-binding transcription factor activity, and positive regulation of DNA-templated transcription (Figure 5A). We intersected tRFtarget, GeneCards, and GTRD databases (binding free energy ≤ −20 kcal/mol) to identify transcription factors that both bind the *Cox2* promoter and are predicted tRFdb-3026a targets (Figure 5B). RT-qPCR validation identified *Pbx1*, a transcription factor significantly upregulated in hypoxic mPAECs, as the top candidate (Figure 5C). The elevation of *Pbx1* mRNA and PBX1 protein induced by hypoxia was reversed by tRFdb-3026a mimics in hypoxic mPAECs (Figure 5D-E). Dual-luciferase reporter assays confirmed an interaction of tRFdb-3026a with the *Pbx1* 3’-UTR, as tRFdb-3026a mimics reduced the luciferase activity of the wild-type reporter, but had no effect on the mutant construct (Figure 5F). Actinomycin D chase further demonstrated that tRFdb-3026a overexpression accelerated the decay of *Pbx1* mRNA (Figure S6C). Therefore, these results establish *Pbx1* as a direct target of tRFdb-3026a. Building on these findings, rescue experiments showed that tRFdb-3026a inhibition reversed the decrease in *Pbx1* expression caused by circTmem59 silencing (Figure 5G-I). We next investigated how *Pbx1* regulates the expression of the *Cox2* gene. After designing and validating the efficiency of *Pbx1* knockdown and overexpression (Figure S6D-E), *Cox2* knockdown did not significantly change *Pbx1* mRNA levels (Figure S6F), whereas *Pbx1* knockdown was found to downregulate *Cox2* (Figure S6G-H), thus, it was concluded that *Pbx1* acts upstream of *Cox2*. ChIP assays showed that PBX1 was preferentially enriched at the P4 region of the *Cox2* upstream sequence (−499 to −1 bp), and this binding was enhanced under hypoxia and inhibited by circTmem59 knockdown (Figure 5J). NCBI Conserved Domain Database (CDD) prediction combined with ChIP validation identified the PBX1 homeodomain as the core domain mediating *Cox2* promoter binding (Figure 5K). Deletion of the homeodomain reduced PBX1-mediated *Cox2* transcriptional activation (Figure S6I).

**Figure 5.**
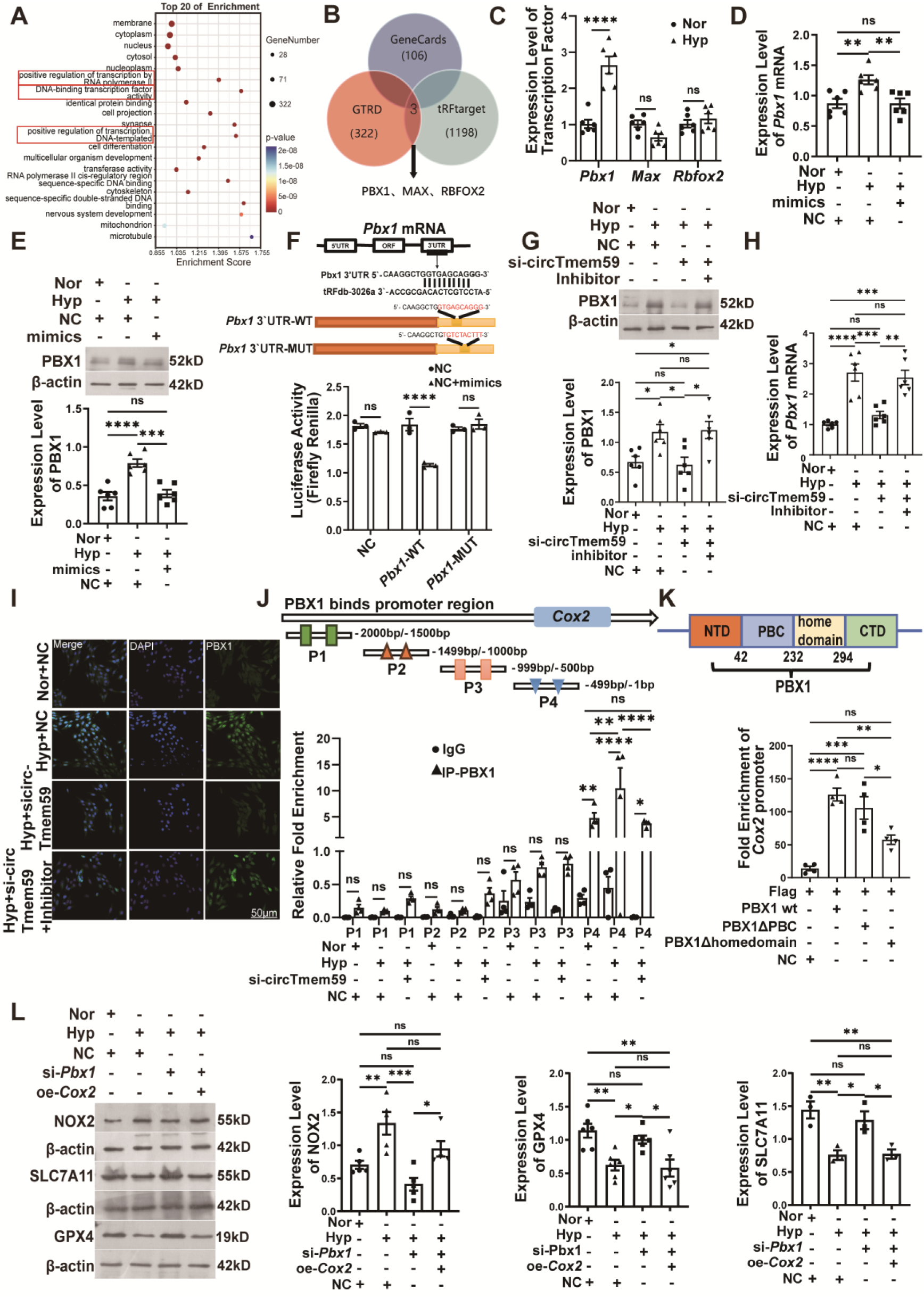
tRFdb-3026a suppresses *Cox2* transcription and endothelial ferroptosis by directly targeting *Pbx1* mRNA. (A) GO enrichment analysis of predicted tRFdb-3026a downstream targets using the DAVID database. (B) Venn diagram showing the intersection of transcription factors predicted by Genecards (106), Gtrd (322), and tRFtarget (1198) databases. (C) RT-qPCR analysis of Pbx1, Max and Rbfox2 expression in mPAECs under normoxia and hypoxia (n=6). (D) RT-qPCR analysis of Pbx1 expression in hypoxic mPAECs transfected with mimics, (n=6). mimics, tRFdb-3026a mimics. (E) Representative Western blot (upper) and quantification (lower) of PBX1 in hypoxic mPAECs transfected with mimics, (n=6). mimics, tRFdb-3026a mimics. (F) Schematic of the tRFdb-3026a binding site in the Pbx1 3’UTR (upper) and dual-luciferase reporter assay using Pbx1 3’UTR-wt and Pbx1 3’UTR-mut co-transfected with NC or tRFdb-3026a mimics (lower) (n=3). (G) Representative Western blot and quantification of PBX1 in hypoxic mPAECs transfected with si-circTmem59 and inhibitor, (n=6). Inhibitor, tRFdb-3026a inhibitor. (H) RT-qPCR analysis of Pbx1 mRNA in hypoxic mPAECs transfected with si-circTmem59 and inhibitor, (n=6). Inhibitor, tRFdb-3026a inhibitor. (I) Immunofluorescence staining of PBX1 (green) in mPAECs under normoxia and hypoxia transfected with si-circTmem59 or inhibitor, (n=3). Inhibitor, tRFdb-3026a inhibitor. Nuclei were counterstained with DAPI (blue). Scale bars, 50μm. (J) ChIP assay of PBX1 binding to the *Cox2* promoter regions (P1: −2000 to −1500 bp; P2: −1499 to −1000 bp; P3: −999 to −500 bp; P4: −499 to −1 bp) in mPAECs under normoxia or hypoxia, with or without circTmem59 knockdown (n = 3). IgG, negative control. (K) ChIP-PCR analysis of PBX1 binding to the *Cox2* promoter in mPAECs transfected with PBX1, PBX1ΔPBC or PBX1Δhomeodomain, (n=4). Δ, deletion. (L) Representative Western blots and quantification of NOX2, GPX4, SLC7A11 in hypoxic mPAECs transfected with si-Pbx1 or oe-*Cox2*, (n=6). si-Pbx1, Pbx1 knockdown; oe-*Cox2*, *Cox2* overexpression. Data are presented as mean ± SEM. ns, not significant; *P < 0.05, **P < 0.01, ***P < 0.001, ****P < 0.0001.

Functionally, *Pbx1* knockdown attenuated hypoxia-induced ferroptosis-associated changes in mPAECs, as shown by reduced FerroOrange staining (Figure S6J), restored GSH levels (Figure S6K), decreased MDA and ferrous iron content (Figure S6L-M), and altered expression of ferroptosis markers (NOX2, SLC7A11, and GPX4) (Figure S6N). Rescue experiments demonstrated that *Cox2* overexpression restored ferroptosis in *Pbx1*-silenced cells, as assessed by WB (Figure 5L), FerroOrange staining and ferrous iron quantification (Figure S6O-P), MDA/GSH assays (Figure S6Q-R). These findings support a circTmem59–tRFdb-3026a–*Pbx1*–*Cox2* regulatory axis that drives ferroptosis in hypoxic mPAECs. Mechanistically, circTmem59 sequesters tRFdb-3026a to relieve its targeted degradation of *Pbx1* mRNA; the upregulated PBX1 protein activates *Cox2* transcription, ultimately promoting ferroptosis in mPAECs.

### PKA-associated PBX1 nuclear accumulation supports feedback regulation of *Cox2* expression

Our preceding experiments showed that PBX1 activates *Cox2* transcription. As nuclear localization is generally required for the activity of transcription factors, we first determined the subcellular distribution of PBX1 in hypoxic mPAECs. Cytoplasmic-nuclear fractionation showed that hypoxia promoted PBX1 nuclear accumulation (Figures 6A-B), suggesting that hypoxia potentiates PBX1 transcriptional activity through enhanced nuclear localization. To identify the reasons for hypoxia-induced nuclear enrichment of PBX1, we performed bioinformatic analysis of PBX1-interacting proteins using the STRING database. Among the predicted interactors, PRKACA (the catalytic subunit of PKA) was chosen based on the known function of cAMP-PKA in regulating the nuclear translocation of transcription factors (Figure 6C). Molecular docking predicted a stable binding interface between PBX1 and PRKACA (Figure 6D). Therefore, we examined whether the PBX1-PKA interaction mediates hypoxia-induced nuclear accumulation of PBX1. Co-immunoprecipitation confirmed the endogenous PRKACA-PBX1 interaction in mPAECs (Figure 6E). H-89 reduced p-CREB levels, consistent with reduced PKA signaling (Figure 6F). Consistently, we observed that H-89 treatment significantly inhibited hypoxia-induced PBX1 nuclear accumulation (Figure 6G-H). ChIP assays showed that H-89 attenuated PBX1 binding to the *Cox2* promoter under hypoxia (Figure 6I). These results suggest that PKA-associated signaling contributes to PBX1 nuclear accumulation and *Cox2* regulation. To clarify the relationship between the PKA pathway and the circTmem59 regulation, we assessed p-CREB levels following circTmem59 knockdown. circTmem59 silencing did not significantly alter p-CREB levels under hypoxia (Figure 6J). In contrast, *Cox2* knockdown reduced p-CREB levels, which were restored by PGE2 supplementation (Figure 6K–L), supporting the involvement of PGE2 in *Cox2*-dependent regulation of PKA-associated signaling. We next investigated whether *Cox2* promotes PBX1 nuclear accumulation via PKA activation. Cytoplasmic-nuclear fractionation showed that *Cox2* overexpression promoted PBX1 nuclear accumulation, which was attenuated by H-89 (Figure 6M-N). Rescue experiments showed that *Cox2* overexpression upregulated endogenous *Cox2* expression, and this effect was diminished by H-89 or *Pbx1* knockdown (Figure 6O). These results support a feedback model in which *Cox2*-dependent PGE2 production reinforces PBX1 nuclear accumulation and endogenous *Cox2* expression through PKA-associated signaling.

**Figure 6.**
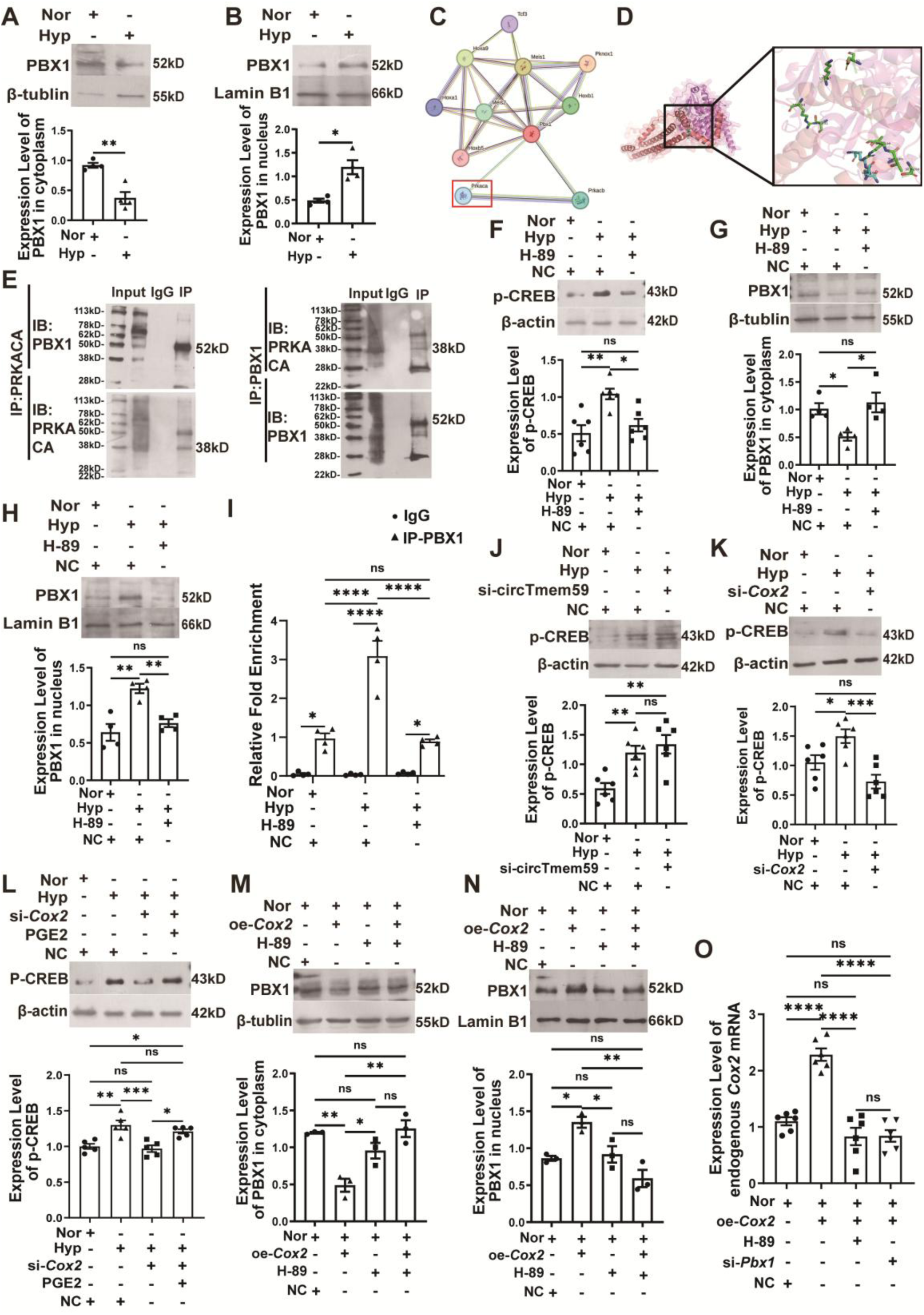
PKA-associated PBX1 nuclear accumulation supports feedback regulation of *Cox2* expression. (A and B) Western blot analysis (upper) and quantification (lower) of PBX1 in the cytoplasmic A), (n=4) and nuclear B) fractions of mPAECs under normoxia and hypoxia, (n=4). β-tubulin and Lamin B1 were used as the cytoplasmic and nuclear markers. (C) STRING-based prediction of PBX1-interacting proteins. (D) Molecular docking analysis of the interaction between PKA (PRKACA) and PBX1. (E) Reciprocal Co-IP assay of PKA (PRKACA) and PBX1 in mPAECs. Input, cell lysate; IgG, negative control; IP, immunoprecipitation; IB, immunoblotting. (F) Western blot analysis of p-CREB in hypoxic mPAECs treated with H-89, (n=6). H-89, PKA inhibitor. (G-H) Western blot analysis and quantification of PBX1 in the cytoplasmic G) and nuclear H) fractions in hypoxic mPAECs treated with H-89, (n=4). β-tubulin and Lamin B1 were used as the cytoplasmic and nuclear markers. H-89, PKA inhibitor. (I) ChIP-PCR analysis of PBX1 binding to the *Cox2* promoter in hypoxic mPAECs with or without H-89 treatment. H-89, PKA inhibitor, (n=4). (J) Western blot analysis and quantification of p-CREB in hypoxic mPAECs transfected with si-circTmem59, (n=6). (K) Western blot analysis and quantification of p-CREB in hypoxic mPAECs transfected with si-Cox2, (n=6). (L) Western blot analysis and quantification of p-CREB in hypoxic mPAECs treated with si-*Cox2* or PGE2, (n=6). (M and N) Western blot analysis and quantification of PBX1 in the cytoplasmic M) and nuclear N) fractions of mPAECs under normoxia treated with oe-*Cox2* or H-89, (n=3). β-tubulin and Lamin B1 were used as cytoplasmic and nuclear markers. H-89, PKA inhibitor. (O) RT-qPCR analysis of *Cox2* in normoxic mPAECs transfected with oe-*Cox2* or si-Pbx1, and treated with H-89, (n=6). H-89, PKA inhibitor. Data are presented as mean ± SEM. ns, not significant; *P < 0.05, **P < 0.01, ***P < 0.001, ****P < 0.0001.

## Discussion

Our study identifies circTmem59 as a regulator of ferroptosis-associated injury in hypoxic mPAECs and pulmonary vascular remodeling in experimental PH. The findings extend current understanding in three ways. First, RNA interaction and rescue experiments support a noncanonical interaction between circTmem59 and tRFdb-3026a and link this interaction to ferroptotic injury in hypoxic PAECs. Second, this interaction regulates PBX1-dependent *Cox2* expression and downstream PGE2 production, linking RNA regulation to altered AA metabolism. Third, additional data suggest that PGE2 reinforces *Cox2* expression through PKA-associated PBX1 nuclear accumulation, providing a potential feedback mechanism. Together, these findings provide a mechanism for further investigation of RNA-dependent metabolic regulation in hypoxic endothelial cells.

Iron-dependent, lipid peroxidation-driven ferroptosis represents a core pathological event of PVR in PH [8, 35]. Given the endothelial-predominant upregulation of circTmem59 under hypoxic conditions, we have demonstrated that circTmem59 plays a causal role in PH progression through AAV9-mediated function interventions in vivo, as well as targeted manipulation of PAECs in vitro. Targeted knockdown of circTmem59 inhibited hypoxia-induced ferroptosis in PAECs, as shown by reduced lipid peroxidation and iron dyshomeostasis. These results establish circTmem59 as an upstream regulator of endothelial ferroptosis in PH, positioning PAEC ferroptosis as a central event in hypoxic vascular remodeling and filling a critical knowledge gap. These results support further investigation of circTmem59 inhibition as an approach to limiting pulmonary vascular injury in PH.

Here we show that *Cox2*/PGE2-driven AA metabolic reprogramming serves as a central node connecting lipid metabolic disturbance to endothelial ferroptosis, representing a key driver of ferroptosis in PH. Our results reveal that circTmem59 increases *Cox2* expression and PGE2 production and promotes lipid peroxidation in PAECs, implicating *Cox2*-dependent AA metabolism in this process. Targeted modulation of *Cox2* expression and PGE2 production significantly reduced circTmem59-mediated ferroptosis. Previous studies on the *Cox2*/PGE2 axis in PH have mainly focused on its roles in regulating pulmonary vascular tone, inflammatory responses, and smooth muscle cell remodeling[36, 37]. However, its role in endothelial ferroptosis under hypoxic conditions has not been studied. These findings provide a metabolic target for ferroptosis-directed therapeutic intervention against PH.

We have also explored a noncanonical circTmem59 – tRFdb-3026a regulatory interaction linked to *Cox2*/PGE2 signaling in PH. RNA interaction and site-directed mutagenesis assays demonstrated a sequence-specific interaction between circTmem59 and tRFdb-3026a. Together with the Pbx1 3′UTR reporter, mRNA decay and rescue experiments, these findings support a model in which circTmem59 modulates *Pbx1* expression through its interaction with tRFdb-3026a, thereby influencing PBX1-dependent *Cox2* transcription. These findings extend beyond the current model of research on non-coding RNA research, wherein previous circRNA studies have largely focused on the canonical miRNA-sponging ceRNA mechanism[38, 39]. Although potential circRNA–tsRNA interactions have been suggested[34], their role in PH has remained unknown. Our data demonstrate that circRNA-mediated tsRNA sequestration contributes to PH pathogenesis, thereby filling a gap in the transcriptional regulation of aberrant *Cox2* overexpression in PH and defining a novel non-coding RNA-mediated mode of endothelial homeostasis regulation.

Based on the above core regulatory axis, additional experiments support feedback regulation of *Cox2* expression. The *Cox2*/PGE2 pathway may promote PBX1 nuclear accumulation through PKA-associated signaling, thereby enhancing *Cox2* transcription and forming a positive feedback loop. Although circTmem59 silencing reduced *Cox2* expression and PGE2 production, it did not significantly change p-CREB levels. This difference may reflect differences in the extent of *Cox2* suppression or additional inputs into CREB phosphorylation. These possibilities remain to be examined. Aberrant *Cox2* activation is associated with oxidative stress in several pulmonary diseases[40, 41]. However, the intrinsic molecular mechanism of this activation has remained undefined. This proposed feedback loop may help explain sustained *Cox2* expression in hypoxic PAECs.

Several limitations of this study should be acknowledged. Although PGE2 can activate the PKA pathway through EP receptors[42–44], the EP receptor subtype through which PGE2 activates the PKA/PBX1 feedback loop was not identified. Although the plasma findings provide preliminary human evidence, the clinical relevance of circTmem59 and tRFdb-3026a requires confirmation in larger, independent and clinically characterized PH cohorts.

## Conclusion

Our findings support a mechanism in which circTmem59 sequesters tRFdb-3026a to enhance PBX1-dependent *Cox2* expression, linking circRNA–tsRNA crosstalk to altered AA metabolism and endothelial ferroptosis. These findings provide a mechanistic basis for further investigation of circTmem59 as a potential target for limiting pulmonary vascular remodeling.

## Acknowledgements

We thank members of Professor Zhu’s laboratory for advice and support.

## Authors’ contributions

YG contributed to conceptualization, data curation, validation and drafting the original manuscript. SS developed the research methodology. TN was involved in validation and data curation. DG, XL, HF, XZ, SW, HaY, YX, LZ, QB, WQ and CM performed the validation work. HanY supervised the study. DZ contributed to conceptualization, resource provision and study supervision. All authors read and approved the final manuscript.

## Ethics approval and consent to participate

All animal experimental protocols were approved by the Animal Ethics Committee of Harbin Medical University (Approval No. 20260611001) and complied with EU Directive 2010/63/EU. The collection and use of human plasma samples were approved by the Ethics Committee of Harbin Medical University (Daqing Campus) (Approval No. HMUDQ20250409001) and conducted in accordance with the Declaration of Helsinki. Informed consent was obtained from all participants.

## Data availability

The datasets used and/or analysed during the current study are available from the corresponding author on reasonable request.

