## Supplemental Data 1 for "circTmem59–tRNA-derived fragment crosstalk promotes endothelial ferroptosis via arachidonic acid metabolism in pulmonary hypertension"

Gaoxin District, Daqing 163319, Heilongjiang Province, People`s Republic of China

Daling Zhu, College of Pharmacy, Harbin Medical University, Baojian Road, Nangang District, Harbin, 150081, Heilongjiang, China. Phone number: +011 86 459 8153555; E-mail address: zhudaling@hrbmu.edu.cn

*These authors contributed equally to this work.

**A**

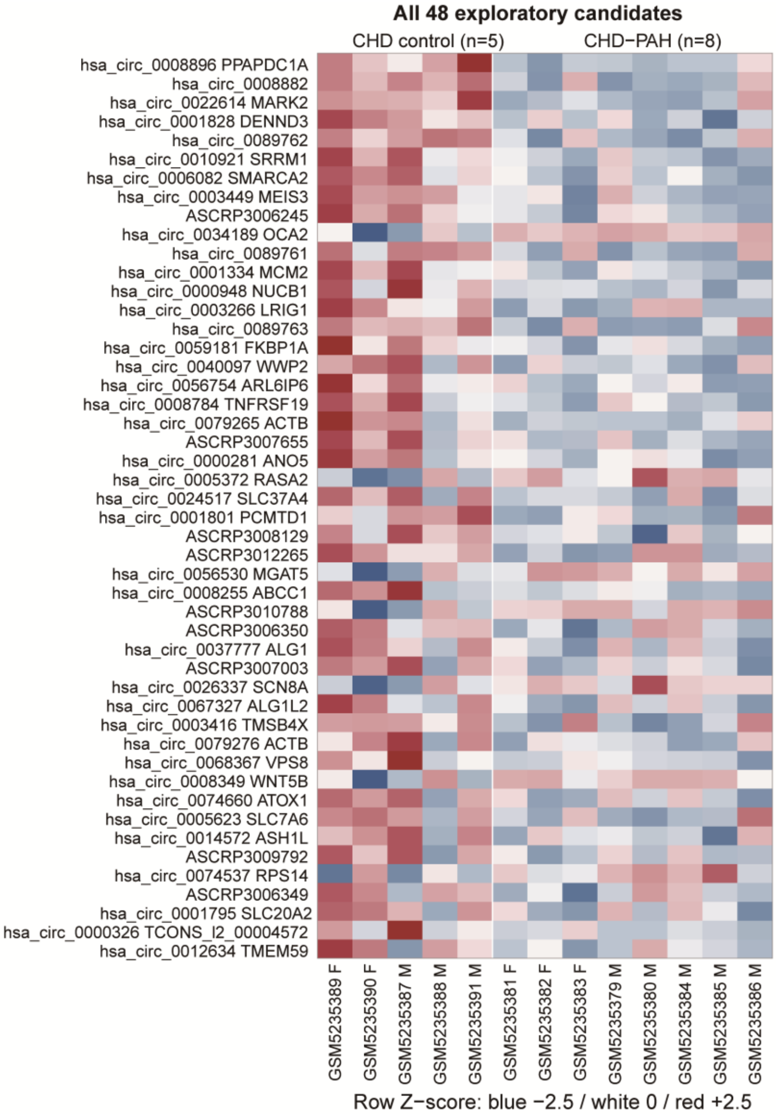



**B**

| Host gene | GEO probe ID | Arraystar name | Human circBase ID | Human circBank ID | Mouse circBank ID | Length (nt) Human / mouse |
| --- | --- | --- | --- | --- | --- | --- |
| PLPP4 | ASCRP3004840 | hsa_circRNA_100696 | hsa_circ_0008896 | hsa_PPAPDC1A_0001700 | mmu_Plpp4_0002000 | 280 / 280 |
| TMEM59 | ASCRP3007587 | hsa_circRNA_100236 | hsa_circ_0012634 | hsa_TMEM59_0001400 | mmu_Tmem59_0008000 | 317 / 317 |
| RASA2 | ASCRP3012788 | hsa_circRNA_005372 | hsa_circ_0005372 | hsa_RASA2_0007900 | mmu_Rasa2_0046000 | 336 / 336 |
| WWP2 | ASCRP3003911 | hsa_circRNA_040097 | hsa_circ_0040097 | hsa_WWP2_0004100 | mmu_Wwp2_0011000 | 235 / 235 |

**Figure S1**

(A) Heatmap of the 48 circRNA probes selected from GSE171827. Colors show row Z-scores, with display limits of −2.5 to 2.5. (B) Information on the four selected circRNA pairs, including host genes, GEO probe IDs, Arraystar names, human circBase IDs, human and mouse circBank IDs, and sequence lengths.

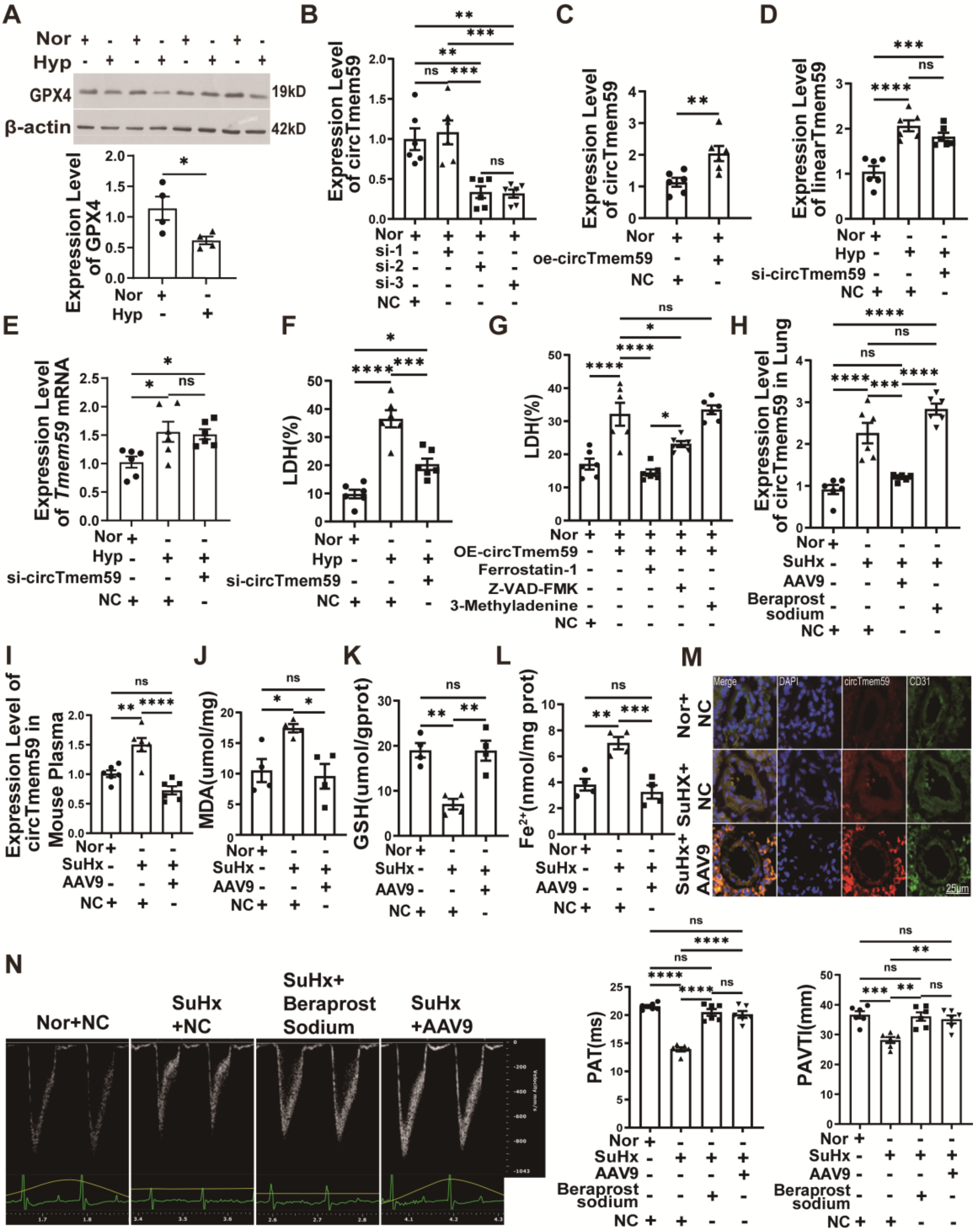


**Figure S2**

(A) Representative Western blot and quantification of the GPX4 expression in normoxic and hypoxic mPAECs, (n=4). Hyp, hypoxia; Nor, normoxia. (B and C) RT-qPCR analysis of circTmem59 expression in mPAECs following knockdown or overexpression under normoxia (n=6). Nor, normoxia; oe, overexpression; si, small interfering RNA. (D and E) RT-qPCR analysis of linear Tmem59 transcript and parental *Tmem59* mRNA expression in hypoxic mPAECs transfected with si-circTmem59, (n=6). (F) LDH release assay in hypoxic mPAECs transfected with si-circTmem59, (n=6). (G) LDH release in normoxic mPAECs transfected with the control vector or circTmem59 overexpression construct, with or without ferrostatin-1, Z-VAD-FMK or 3-methyladenine treatment, (n=6). (H-I) RT-qPCR analysis of circTmem59 expression in lung tissue and plasma from SuHx-induced PAH mice treated with AAV9-ASO-circTmem59 or beraprost sodium (positive control), (n=6). (J-L) Quantification of MDA, GSH and ferrous iron levels in lung tissue from SuHx-induced PAH mice treated with AAV9-ASO-circTmem59, (n=4). (M) Representative image of circTmem59 (red)and CD31 (green) colocalization in mouse lung tissues detected by FISH, (n=3). Nuclei were counterstained with DAPI (blue). Scale bars, 25µm. (N) Echocardiographic images (left) and quantifications (right) of PAAT and PA VTI in SuHx mice treated with AAV9-ASO-circTmem59 or beraprost sodium, (n=6). AAV9, AAV9-ASO-circTmem59. Data are presented as mean ± SEM. ns, not significant; $*P < 0.05$, $**P < 0.01$, $***P < 0.001$, $****P < 0.0001$.

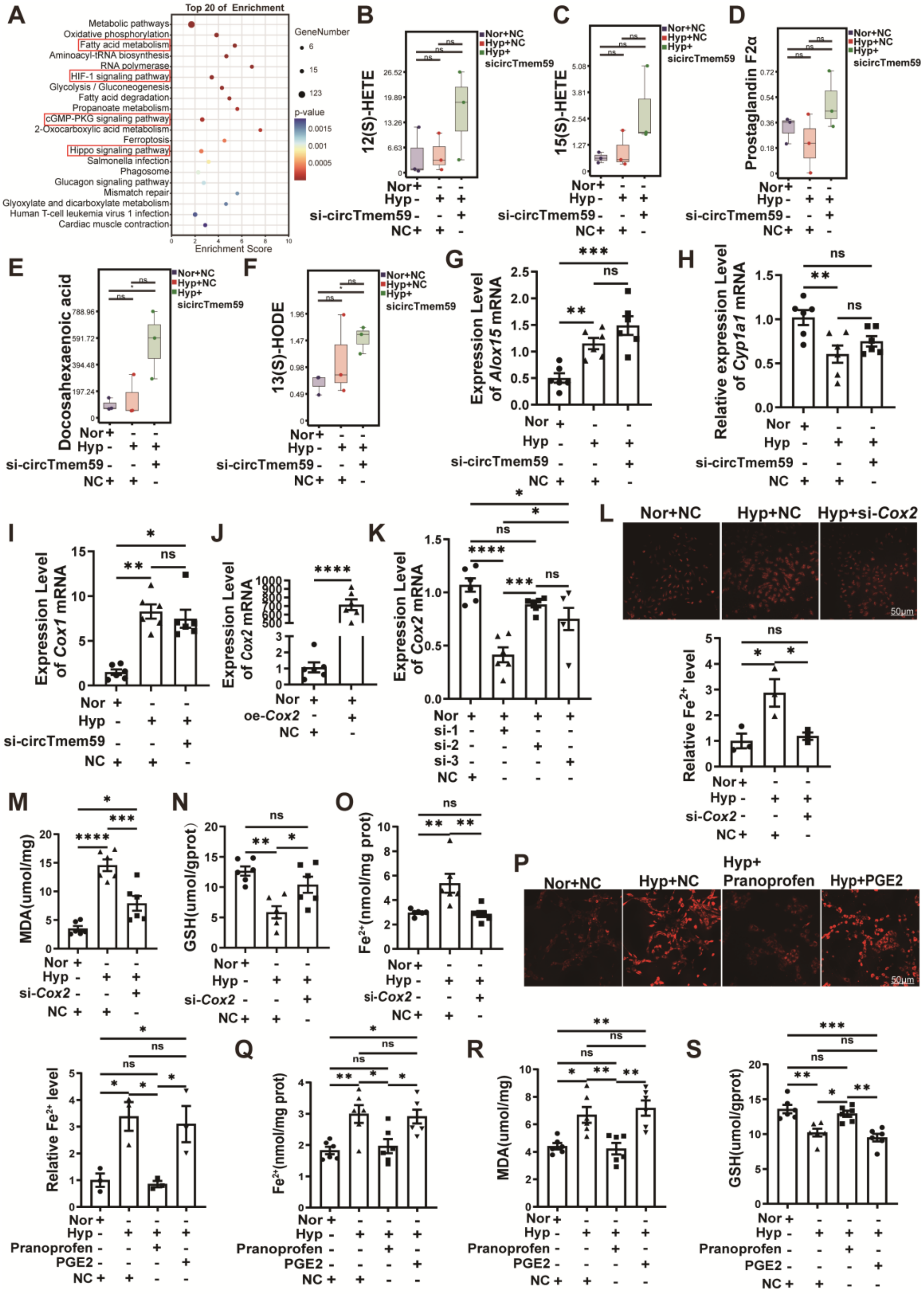



**Figure S3**

(A) KEGG pathway enrichment of circTmem59-interacting proteins. (B-F) Quantification of 12(S)-

HETE, 15(S)-HETE, Prostaglandin F2α, Docosahexaenoic acid, 13(S)-HODE in hypoxic mPAECs transfected with si-circTmem59, (n=3). (G-I) RT-qPCR analysis of *Alox15* and *Cyp1a1*, *Cox1* mRNA levels in hypoxic mPAECs transfected with si-circTmem59, (n=6). (J-K) Verification of *Cox2* overexpression (J) and knockdown (K) efficiency in mPAECs, verified via RT-qPCR, (n = 6). oe-*Cox2*, *Cox2* overexpression; si, Cox2 knockdown. (L) Representative FerroOrange staining images (upper) and relative fluorescence intensity (lower) in hypoxic mPAECs transfected with si-*Cox2*, (n =3). Scale bar, 50 μm. (M-O) Quantification of MDA, GSH and intracellular ferrous iron levels in hypoxic mPAECs transfected with si-*Cox2*, (n=6). (P) Representative FerroOrange staining images and relative fluorescence intensity in hypoxic mPAECs treated with PGE2 or Pranoprofen, (n =3). Scale bar, 50 μm. (Q-S) Quantification of intracellular ferrous iron, MDA and GSH levels in hypoxic mPAECs treated with PGE2 or Pranoprofen, (n=6). Data are presented as mean ± SEM. ns, not significant; *$P < 0.05$, **$P < 0.01$, ***$P < 0.001$, ****$P < 0.0001$.

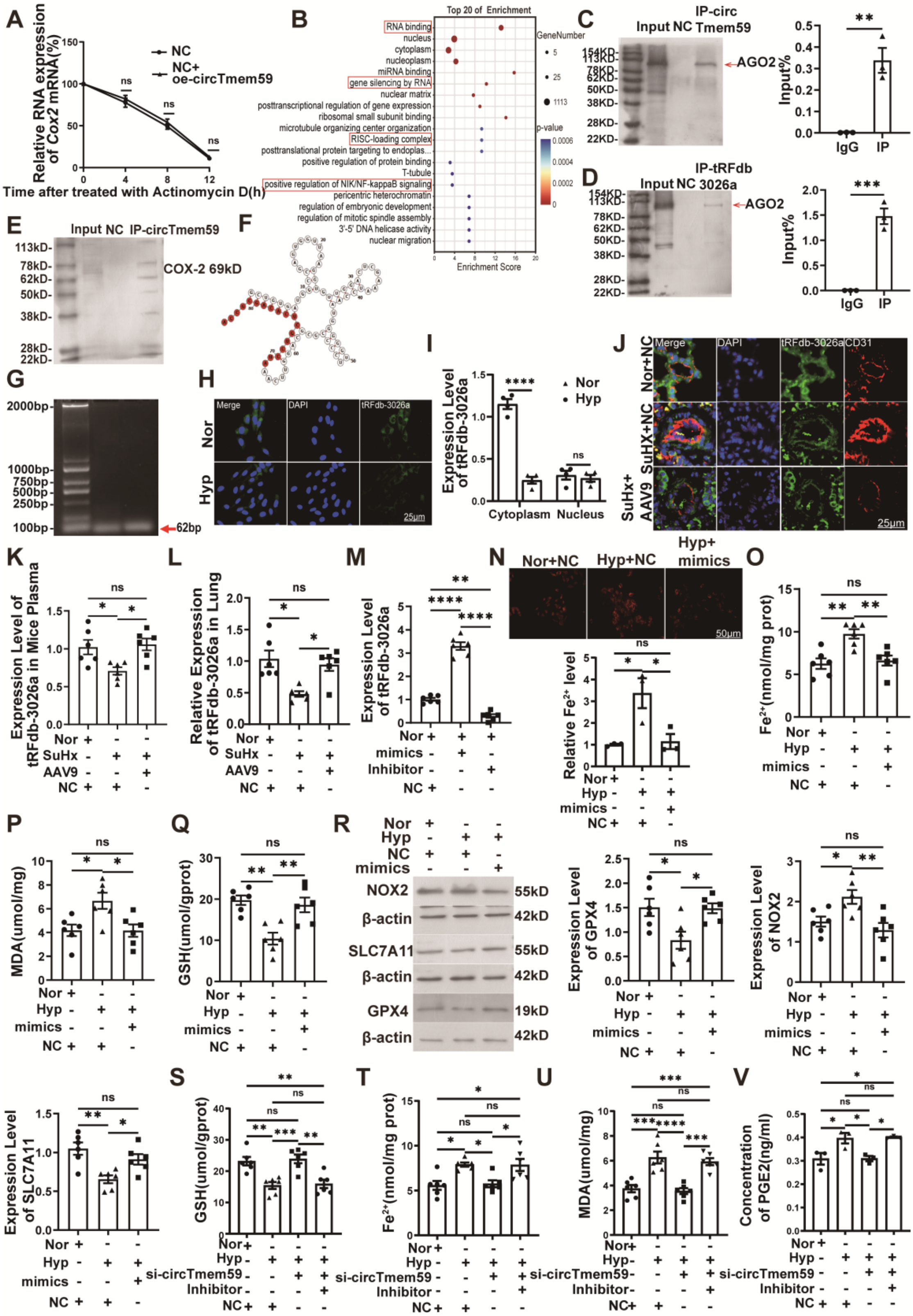


**Figure S4**

(A) Actinomycin D assay of *Cox2* mRNA stability in mPAECs transfected with NC or oe-circTmem59 (n=6). (B) DAVID GO enrichment analysis of circTmem59-interacting proteins. (C–D) RNA pull-down (left) and RIP (right) assays of AGO2 association with circTmem59 (C) or tRFdb-3026a (D) in mPAECs (n=3). Input, total cell lysate; IgG, negative control. (E) COX-2 detection by Western blot after RNA pull-down with a biotin-labeled circTmem59 probe (n=3). (F) Genomic origin of tRFdb-3026a from the T-loop of tRNA-Ser-CGA-1-1, as annotated in the tRFdb database. (G) Agarose gel of the tRFdb-3026a RT-PCR product. M, DNA size marker. (H) FISH localization of tRFdb-3026a (green) in normoxic and hypoxic mPAECs (n=3). (I) RT-qPCR analysis of cytoplasmic and nuclear tRFdb-3026a under normoxia and hypoxia (n=3). (J) Colocalization of tRFdb-3026a (green) and CD31 (red) in mouse lung tissues (n=3). DAPI, blue; scale bars in H and J, 25 μm. (K–L) RT-qPCR analysis of tRFdb-3026a in plasma and lung tissues from SuHx-induced PAH mice treated with AAV9-ASO-circTmem59 (n=6). (M) Validation of tRFdb-3026a mimics and inhibitor by RT-qPCR (n=6). (N) FerroOrange images and fluorescence quantification in hypoxic mPAECs transfected with mimics (n=3). Scale bars, 50 μm. (O–Q) Intracellular ferrous iron, MDA and GSH levels (n=6). (R) Western blots and quantification of NOX2, SLC7A11 and GPX4 (n=6). N–R show hypoxic mPAECs transfected with mimics. (S-U) Quantification of GSH, intracellular ferrous iron and MDA levels in hypoxic mPAECs transfected with si-circTmem59 or inhibitor, (n=6). Inhibitor, tRFdb-3026a inhibitor. (V) ELISA quantification of PGE2 in hypoxic mPAECs transfected with si-circTmem59 or inhibitor, (n=3). Inhibitor, tRFdb-3026a inhibitor. Data are presented as mean ± SEM. ns, not significant; $*P < 0.05$, $**P < 0.01$, $***P < 0.001$, $****P < 0.0001$.

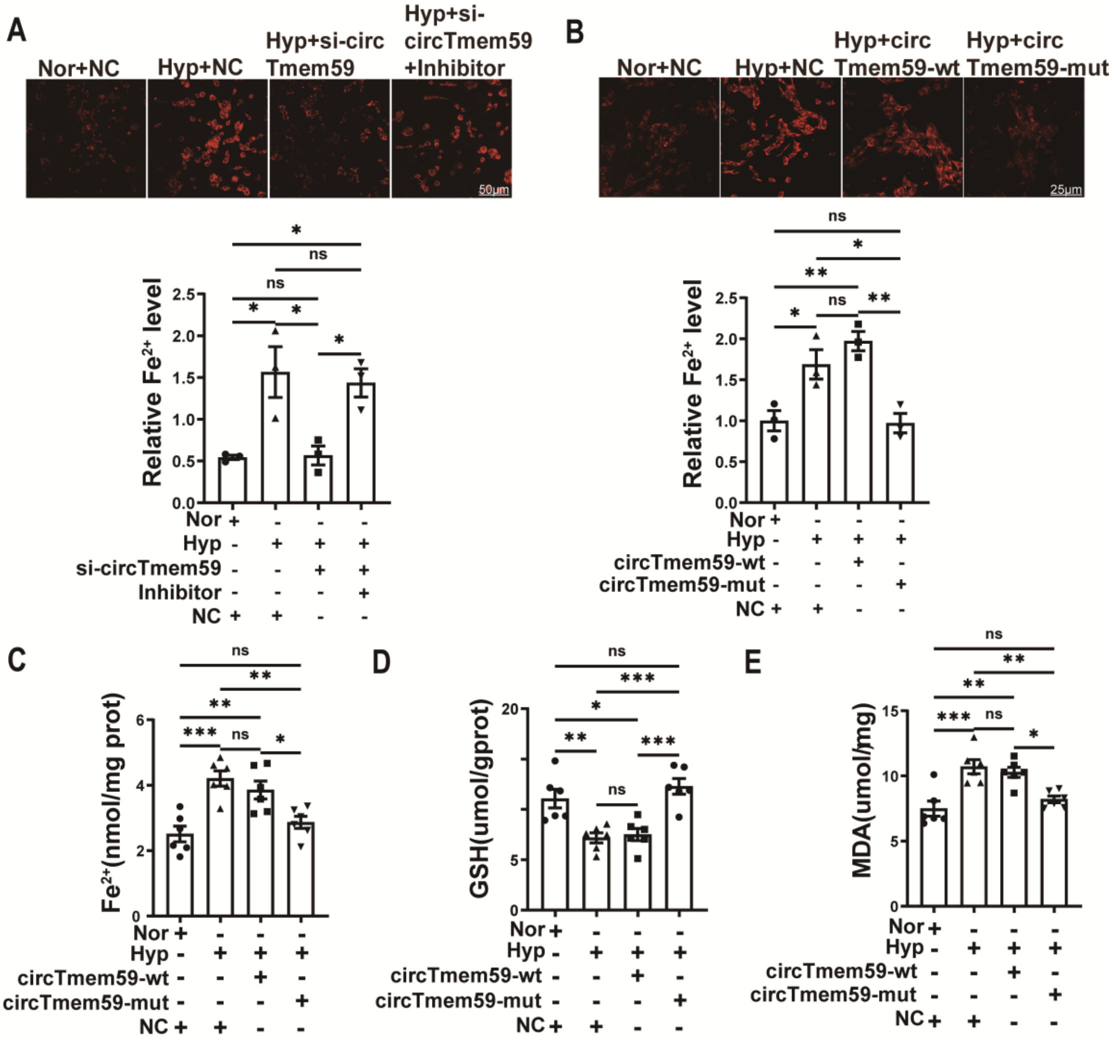


**Figure S5**

(A) Representative FerroOrange staining images (upper) and relative fluorescence intensity (lower) in hypoxic mPAECs transfected with si-circTmem59 or inhibitor, (n=3). Scale bars, 50μm. Inhibitor, tRFdb-3026a inhibitor. (B) Representative FerroOrange staining images (upper) and relative fluorescence intensity (lower) in mPAECs under normoxia, hypoxia, and hypoxia with circTmem59-wt or circTmem59-mut, (n=3). Scale bars, 25μm. (C-E) Quantification of intracellular ferrous iron, GSH and MDA levels in mPAECs under normoxia, hypoxia, and hypoxia with circTmem59-wt or circTmem59-mut, (n=6). Data are presented as mean ± SEM. ns, not significant; *$P < 0.05$, **$P < 0.01$, ***$P < 0.001$, ****$P < 0.0001$.

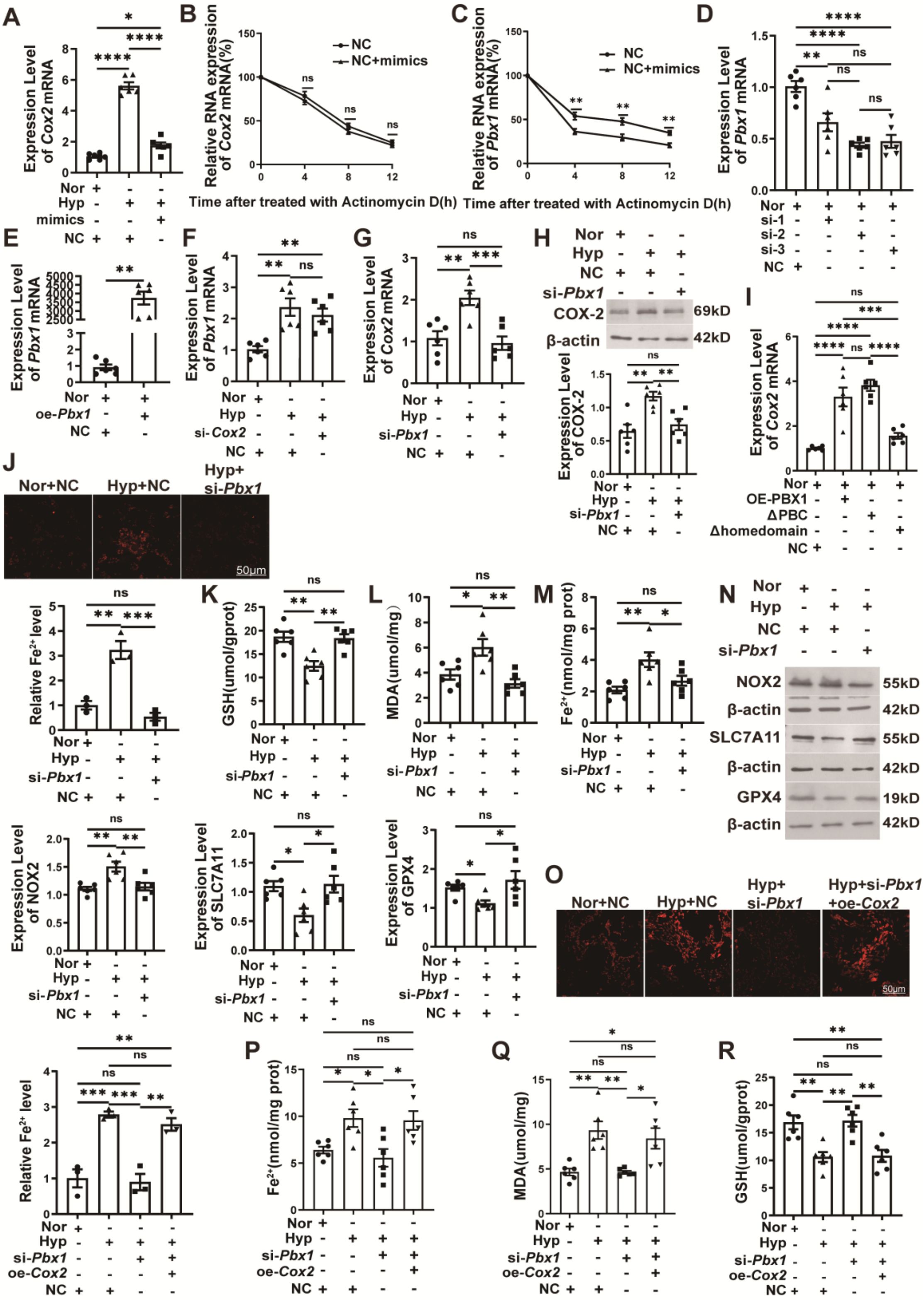


**Figure S6**

(A) RT-qPCR analysis of *Cox2* mRNA in hypoxic mPAECs transfected with mimics, (n=6). mimics, tRFdb-3026a mimics. (B) Actinomycin D stability assay of *Cox2* mRNA in mPAECs transfected with NC or mimics, (n=6). NC, negative control; mimics, tRFdb-3026a mimics. (C) Actinomycin D stability assay of *Pbx1* mRNA in mPAECs transfected with NC or tRFdb-3026a mimics, (n=6). negative control; mimics, tRFdb-3026a mimics. (D) RT-qPCR verification of *Pbx1* knockdown efficiency in mPAECs transfected with si-*Pbx1*, (n=6). si, small interfering RNA targeting Pbx1. (E) RT-qPCR assessment of *Pbx1* overexpression efficiency in mPAECs transfected with oe-*Pbx1*, (n=6). oe-*Pbx1*, *Pbx1* overexpression. (F) RT-qPCR analysis of *Pbx1* mRNA in mPAECs transfected with si-*Cox2*, (n=6). (G) RT-qPCR analysis of *Cox2* mRNA in mPAECs transfected with si-*Pbx1*, (n=6). (H) Western blot and quantification of COX2 in hypoxic mPAECs transfected with si-*Pbx1*, (n=6). (I) RT-qPCR analysis of *Cox2* mRNA in mPAECs transfected with PBX1, PBX1ΔPBC, or PBX1Δhomeodomain, (n=6). Δ, deletion. (J) Representative FerroOrange staining images (upper) and relative fluorescence intensity (lower) in hypoxic mPAECs transfected with si-*Pbx1*, (n=3). Scale bars, 50μm. (K-M) Quantification of GSH, MDA and intracellular ferrous iron levels in hypoxic mPAECs transfected with si-*Pbx1,* (n=6). (N) Representative Western blots and quantification of NOX2, SLC7A11, GPX4 in hypoxic mPAECs transfected with si-*Pbx1*, (n=6). (O) Representative FerroOrange staining images and relative fluorescence intensity in hypoxic mPAECs transfected with si-*Pbx1* or oe-*Cox2*, (n=3). Scale bars, 50μm. (P-R) Quantification of intracellular ferrous iron, MDA, and GSH levels in hypoxic mPAECs transfected with si-*Pbx1* or oe-*Cox2*, (n=6). Data are presented as mean ± SEM. ns, not significant; $*P < 0.05$, $**P < 0.01$, $***P < 0.001$, $****P < 0.0001$.

### Table S1-Animals (in vivo studies)

| Species | Vendor or Source | Background | Sex | Persistent ID / |
| --- | --- | --- | --- | --- |

| | | Strain | | URL |
|---|---|---|---|---|
| **Mouse** | **Laboratory Animal Center of the Second Affiliated Hospital of Harbin Medical University** | **C57BL/6J** | **Male** | |

### Table S2-Antibodies

| Target antigen | Vendor or Source | Catalog # | Working concentration | Persistent ID / URL |
|---|---|---|---|---|
| **NOX2** | **Boster** | **BM4576** | **1ug/ml** | **https://boster.com/index/products/productslist?fcatid=all&keywords=BM4576** |
| **SLC7A11** | **Boster** | **BM5318** | **0.5ug/ml** | **https://boster.com/index/products/productslist?fcatid=all&keywords=BM5318&clicksearch=1** |
| **GPX4** | **Boster** | **BM5231** | **0.5ug/ml** | **https://boster.com/index/products/productslist?fcatid=all&keywords=BM5231&clicksearch=1** |
| **PBX1** | **Proteintech** | **18204-1-AP** | **1ug/ml** | **https://www.ptgcn.com/products/PBX1-Antibody-18204-1-AP.htm** |
| **COX-2** | **Proteintech** | **12375-1-AP** | **0.3ug/ml** | **https://www.ptgcn.com/products/PTGS2-Antibody-12375-1-AP.htm** |
| **p-CREB** | **abclonal** | **AP0019SP** | **1ug/ml** | **https://abclonal.com.cn/catalog/AP0019SP** |
| **Lamin B1** | **Proteintech** | **12987-1-AP** | **0.5ug/ml** | **https://www.ptgcn.com/products/LMNB1-Antibody-12987-1-AP.htm** |
| **β-Tubulin** | **abmart** | **R20005** | **1ug/ml** | **https://www.ab-mart.com.cn/page.aspx?node=%2059%20&id=%2049742** |
| **CD31** | **Proteintech** | **11265-1-AP** | **1ug/ml** | **https://www.ptgcn.com/products/PECAM1-Antibody-11265-1-AP.htm** |
| **β-actin** | **Proteintech** | **66009-1- Ig** | **1ug/ml** | **https://www.ptgcn.com/products/Pan-Actin-Antibody-66009-1-Ig.htm** |
| **PRKACA** | **Proteintech** | **27398-1-AP** | **1ug/ml** | **https://www.ptgcn.com/products/PRKACA-Antibody-27398-1-AP.htm** |

### Table S3-Cultured Cells

| Name | Vendor or Source | Sex (F, M, or unknown) | Persistent ID / URL |
| --- | --- | --- | --- |
| **Mouse PAECs** | **Mouse from Harbin Medical University** | **M** | |
| **Mouse PASMCs** | **Mouse from Harbin Medical University** | **M** | |
| **HEK293T** | **Purchased from Pricella Biotechnology Co** | **unknown** | |
| **Human PAECs** | **Purchased from Hunan Fenghui Biotechnology Co., Ltd. (Changsha, China).** | **N/A** | |

### Table S4-Other

| Description | Source / Repository | Persistent ID / URL |
| --- | --- | --- |
| **Fluorescence In Situ Hybridization Kit** | **GenePharma** | **https://www.genepharma.com/** |
| **GSH and GSSG assay kits** | **Beyotime Biotechnology** | **https://www.beyotime.com/product/S0053.htm** |
| **Lipid peroxidation (MDA) assay kit** | **Beyotime Biotechnology** | **https://www.beyotime.com/product/S0131S.htm** |
| **Ferrous iron ($Fe^{2+}$) assay kit** | **Solarbio Life Sciences** | **https://www.solarbio.com/goodsInfo?id=153773** |
| **RIP assay Kit** | **BersinBioTM** | **http://www.bersinbio.com/Product/detail/id/12.html** |
| **RNA pulldown Kit** | **BersinBioTM** | **http://www.bersinbio.com/Product/detail/id/13.html** |
| **Lipofectamine® 2000 Reagent** | **Thermo Fisher** | **https://www.thermofisher.cn/order/catalog/product/11668019** |
| **Whole Blood/Plasma/Serum Total RNA Extraction Kit (50T)** | **HaiGene** | **http://www.haigene.cn/html/show-356.html** |
| **Semaxinib** | **MCE** | **https://www.medchemexpress.cn/** |
| **Beraprost sodium** | **MCE** | **https://www.medchemexpress.cn/** |
| **DAPI** | **Beyotime** | **https://www.beyotime.com/product/C1002.htm** |
| **SYBR Green** | **BioGround** | **https://www.toyobo-** |

| | | |
|---|---|---|
| | | **global.com/seihin/xr/lifes cience/products/r_pcr_001.html** |
| **TRIzol reagent** | **Thermo Fisher** | **https://www.thermofisher.cn/cn/zh/home/bran ds/product-brand/trizol.html?** |
| **Protein Marker (G2086)** | **Servicebio** | **https://www.servicebio.cn/search-result?search=G2086** |
| **FBS** | **CLARK** | **https://zn.clarkbio.com/** |

### Table S5-Specific primers and siRNA sequences

| Gene | Strand | Primer Sequence | Application(s) |
|---|---|---|---|
| **Mouse circTmem59** | **Forward** | **GTTGGAGCAGGAGCCTACAA** | **RT-qPCR** |
| | **Reverse** | **TCAGGGACATGAGAGAGATAGACA** | |
| **Mouse *Cox2*** | **Forward** | **TTCAACACACTCTATCACTGGC** | **RT-qPCR** |
| | **Reverse** | **AGAAGCGTTTGCGGTACTCAT** | |
| **Endogenous Mouse *Cox2*** | **Forward** | **GATCCTGGTTTTGTGCTGGC** | **RT-qPCR** |
| | **Reverse** | **CAGTCCAGGTTCAATGGGCT** | |
| **Mouse *Pbx1*** | **Forward** | **AAGCCTGCCTTGTTTAATGTGT** | **RT-qPCR** |
| | **Reverse** | **GCCCAAAGGTTGGAGTTTTCA** | |
| **Mouse *Cyp1a1*** | **Forward** | **GACCCTTACAAGTATTTGGTCGT** | **RT-qPCR** |
| | **Reverse** | **GGTATCCAGAGCCAGTAACCT** | |
| **Mouse *β-actin*** | **Forward** | **CTGTCCCTGTATGCCTCTG** | **RT-qPCR** |
| | **Reverse** | **ATGTCACGCACGATTTCC** | |
| **Mouse U6** | **Forward** | **CGCTTCGGCAGCACATATAC** | **RT-qPCR** |
| | **Reverse** | **TTCACGAATTTGCGTGTCATC** | |
| **Mouse tRFdb-3026a** | **Forward** | **5'-CTTCGTCCATCCTGCTCACA-3'** | **RT-qPCR** |
| | **Reverse** | **5'-GTGCAGGGTCCGAGGT-3'** | |
| **Human** | **Forward** | **TCGTGCGTGACATTAAGGAGAAGC** | **RT-qPCR** |

| | | | |
|---|---|---|---|
| **β-actin** | **Reverse** | **AGGAAGGAAGGCTGGAAGAGTGC** | |
| **Mouse tRFdb-3026a mimics** | **sense (5'-3')** | **AUCCUGCUCACAGCGCCA** | **Gene overexpression** |
| | **Antisense (3'- 5')** | **GCGCUGUGAGCAGGAUUU** | |
| **Mouse circTmem59-siRNA1** | **sense (5'-3')** | **AGAUGUCUAUCUCUCUCAUTT** | **Gene Knockdown** |
| | **Antisense (3'- 5')** | **AUGAGAGAGAUAGACAUCUTT** | |
| **Mouse circTmem59-siRNA2** | **sense (5'-3')** | **CUAUCUCUCUCAUGUCCCUTT** | **Gene Knockdown** |
| | **Antisense (3'- 5')** | **AGGGACAUGAGAGAGAUAGTT** | |
| **Mouse circTmem59-siRNA3** | **sense (5'-3')** | **CUCUCUCAUGUCCCUGAUGTT** | **Gene Knockdown** |
| | **Antisense (3'- 5')** | **CAUCAGGGACAUGAGAGAGTT** | |
| **Mouse *Cox2*-siRNA1** | **sense (5'-3')** | **GACUGGAUUCUAUGGUGAATT** | **Gene Knockdown** |
| | **Antisense (3'- 5')** | **UUCACCAUAGAAUCCAGUCTT** | |
| **Mouse *Cox2*-siRNA2** | **sense (5'-3')** | **CCAGGAGUACAGCUUCAAATT** | **Gene Knockdown** |
| | **Antisense (3'- 5')** | **UUUGAAGCUGUACUCCUGGTT** | |
| **Mouse *Cox2*-siRNA3** | **sense (5'-3')** | **CCAGACUAGAUGACAUUAATT** | **Gene Knockdown** |

| | | | |
| --- | --- | --- | --- |
| | **Antisense (3'- 5')** | **UUAAUGUCAUCUAGUCUGGTT** | |
| **Mouse *Pbx1* siRNA1** | **Sense (5'-3')** | **CACAGAUCAGACAAAUCUATT** | **Gene Knockdown** |
| | **Antisense (5'-3')** | **UAGAUUUGUCUGAUCUGUGTT** | |
| **Mouse *Pbx1* siRNA2** | **Sense (5'-3')** | **GUUUAAUGUGUUGUGUGAATT** | **Gene Knockdown** |
| | **Antisense (5'-3')** | **UUCACACAACACAUUAAACTT** | |
| **Mouse *Pbx1* siRNA3** | **Sense (5'-3')** | **GCAAGUUCAGCUCCAUCCATT** | **Gene Knockdown** |
| | **Antisense (5'-3')** | **UGGAUGGAGCUGAACUUGCTT** | |

**Table S6-Study Design**

| Groups | Sex | Age | Number (prior to experiment) | Number (after termination) | Littermates (Yes/No) | Other description |
| --- | --- | --- | --- | --- | --- | --- |
| **Group 1 (NOR+NC)** | **Male** | **6-9** | **8** | **8** | **Yes** | |
| **Group 2 (HYP+Sugen+NC)** | **Male** | **6-9** | **8** | **7** | **Yes** | |
| **Group 3 (HYP+Sugen+ Beraprost Sodium)** | **Male** | **6-9** | **8** | **8** | **Yes** | |
| **Group 4 (HYP+Sugen+AAV9-ASO-circTmem59)** | **Male** | **6-9** | **8** | **8** | **Yes** | |
